# Conserved m⁶A regulation of *NLRP3* despite divergent inflammasome regulatory programs in human and mouse macrophages

**DOI:** 10.64898/2026.12.14.773837

**Authors:** Natalia Pinello, Xing Huang, Gavin Sutton, Jessica Tieng, Quintin Lee, Xi Yang, Renhua Song, Poshan Yugal Bhattarai, Majid Mehravar, Anyang Zhao, Chinh Ngo, Radwan Nidal Mashaan Al-Zidan, Bowen Rong, Fei Lan, Mark Larance, Ben Roediger, Susan Fletcher, Jocelyn Widagdo, Victor Anggono, Yaara Ofir-Rosenfeld, Jeffrey Chaitow, Davinder Singh-Grewal, Oliver Rausch, Xiangjian Zheng, Si Ming Man, Dan Ye, Justin J-L Wong

## Abstract

Activation of the NLRP3 inflammasome drives a range of inflammatory disorders in humans. Deposition of the RNA modification N^6^-methyladenosine (m^6^A) by the methyltransferase METTL3 has emerged as a key regulator of the immune response. However, the role of METTL3/NLRP3 m^6^A in inflammasome signalling is primarily demonstrated in mouse models of disease associated with NLRP3 inflammasome hyperactivation. The species-specific role of METTL3 and m^6^A in inflammasome signalling remains poorly defined. Using genetic and pharmacological approaches, we demonstrate that METTL3 is essential for NLRP3 inflammasome signalling both in human cells and in mice. While METTL3 methylates multiple transcripts linked to inflammasome signalling, our work highlights *NLRP3* as a direct METTL3 target. We reveal that METTL3 controls m^6^A-dependent *NLRP3* transcription following priming and enhances its translation through the reader protein YTHDF1. Comparing human and mouse macrophage m⁶A landscapes, we find that m⁶A modification of *NLRP3* is conserved, but the broader m⁶A program diverges, for example, in the species-specific modification of the *IL1B/Il1b* and *JAK1/Jak1* transcripts. Despite conserved m⁶A methylation of *IRAK3/Irak3* and *IRAK4/Irak4* in both humans and mice, METTL3-dependent regulation of gene expression is restricted to *IRAK4* in humans, highlighting species-specific differences in upstream regulation of the *NLRP3* inflammasome. Pharmacological inhibition of METTL3 attenuates NLRP3 hyperactivation in peripheral blood mononuclear cells isolated from Cryopyrin Associated Periodic Syndrome (CAPS) patients, including a case carrying an *NLRP3* mutation that renders the potent NLRP3 inhibitor MCC950 ineffective. Together, these findings identify METTL3 and m^6^A as potential targets to fine-tune NLRP3 inflammasome signalling and underscore the value of mapping m^6^A-regulated pathways directly in human, disease-relevant cells.

## Introduction

Inflammasomes are cytosolic immune signaling complexes that, upon stimulation by infectious agents or host-derived molecules, lead to the release of pro-inflammatory cytokines, lytic cell death and inflammation [1–3]. Their assembly is triggered when specific pattern recognition receptors sense pathogen-associated molecular patterns (PAMPs), danger-associated molecular patterns (DAMPs), or other stress signals. Several inflammasome-forming sensors have been described, including the nucleotide-binding domain and leucine-rich repeat receptors (NLRP3, NLRC4) and the absent in melanoma 2-like receptors (AIM2) [4, 5]. Once activated, these sensors initiate inflammasome assembly resulting in activation of caspase-1. In turn, active caspase-1 leads to maturation and secretion of the pro-inflammatory cytokines IL-1β and IL-18, and cleavage of the amino-terminal domain of Gasdermin D (GSDMD). Active GSDMD assembles pores in the cellular membrane that generate ion fluxes, lysis, and cell death by pyroptosis [3, 6–8]. The resulting release of pro-inflammatory cytokines and cellular contents fuels inflammation, which, during infection, can benefit the host by helping control and resolve the threat, but dysregulated inflammasome activation also underlies a range of autoinflammatory and autoimmune diseases [9, 10]. Understanding the molecular mechanisms driving inflammasome activation is therefore essential for developing improved treatments for inflammasome-associated diseases.

N^6^-methyladenosine (m^6^A), the most abundant internal RNA modification of mRNA [11, 12], is catalysed by the METTL3 methyltransferase complex [13]. Through interactions with specific RNA-binding “reader” proteins, m^6^A shapes essential steps of RNA metabolism including splicing, mRNA decay, and translation [14–16]. Although m^6^A has emerged as an essential regulator of the immune response [17–19] and METTL3 has been linked to NLRP3 inflammasome signalling, prior studies have relied predominantly on mouse and rat models [20–23]. Importantly, the conservation of the regulatory effect of METTL3 and m^6^A on inflammasome pathways is still unknown, as is its relevance to inflammatory-linked disorders.

In this study, we show that myeloid-specific *METTL3* ablation dampens NLRP3 inflammasome signalling in both acute and chronic inflammatory mouse models. Depletion of endogenous *METTL3* in human macrophages, followed by reconstitution with catalytically active or inactive METTL3, demonstrates that METTL3 methyltransferase activity is required for NLRP3 activation. Mechanistically, METTL3 promotes NLRP3 transcription by evicting the repressive histone mark H3K9me2 from the NLRP3 promoter and subsequently enhances NLRP3 translation through recruitment of the m⁶A reader YTHDF1. Comparative analyses reveal that m⁶A-dependent regulation of NLRP3 itself is conserved between human and mouse, whereas the broader network of m⁶A-modified genes that converge on inflammasome signaling diverges substantially. Importantly, pharmacological inhibition of METTL3 also attenuates NLRP3 hyperactivation in peripheral blood cells from patients with Cryopyrin-associated Periodic Syndrome (CAPS), a monogenic autoinflammatory disease driven by gain-of-function NLRP3 mutations. These findings identify a previously unrecognised chromatin–epitranscriptomic axis controlling NLRP3 expression, establish the therapeutic potential of METTL3 inhibition in a human genetic disease, and underscore the necessity of species-specific mapping for clinical translation of epitranscriptomic discoveries.

## Results

### METTL3 promotes NLRP3 inflammasome signaling

To investigate how METTL3 depletion affects inflammasome signaling, we generated myeloid-specific METTL3 knockout mice by crossing *Mettl3* flox/flox mice (*Mettl3^fl/fl^*) with the Lysozyme M-Cre (*LysM*-Cre) line (**Figure S1A**) to generate a myeloid-specific METTL3 conditional knockout (*Mettl3^-/-^*) line and confirmed METTL3 depletion in bone marrow-derived macrophages (mBMDMs) (**Figure S1B**). To evaluate inflammasome activation, we stimulated mBMDMs with three different treatments: lipopolysaccharide (LPS) plus Nigericin, to activate the NLRP3 inflammasome [24]; poly (deoxyadenylic-deoxythymidylic) acid sodium salt (poly(dA:dT)), a synthetic analogue of double-stranded DNA, to induce the AIM2 (Absent in Melanoma 2) inflammasome [25]; or *Salmonella enterica* serovar Typhimurium to trigger the NLRC4 (NLR family caspase recruitment domain (CARD)-containing protein 4) inflammasome [26] (**Figure 1A**). Compared with *Mettl3^fl/fl^* cells, *Mettl3^-/-^* macrophages showed a marked reduction in IL-1β release and lytic cell death (measured by LDH release) following stimulation with LPS and Nigericin or poly(dA:dT) (**Figure 1B-C**). Caspase-1 cleavage, indicated by the processing of pro-Caspase-1 into its p20 subunit, was likewise impaired under these conditions (**Figure S1C-D**). In contrast, IL-1β and LDH release was not reduced (**Figure 1B-C**) and caspase-1 cleavage remained unaffected (**Figure S1E**) upon infection with *S.* Typhimurium. Combined, these findings suggest that METTL3 is essential for NLRP3 and AIM2 inflammasome activation but is dispensable for NLRC4 inflammasome activation.

**Figure 1.**
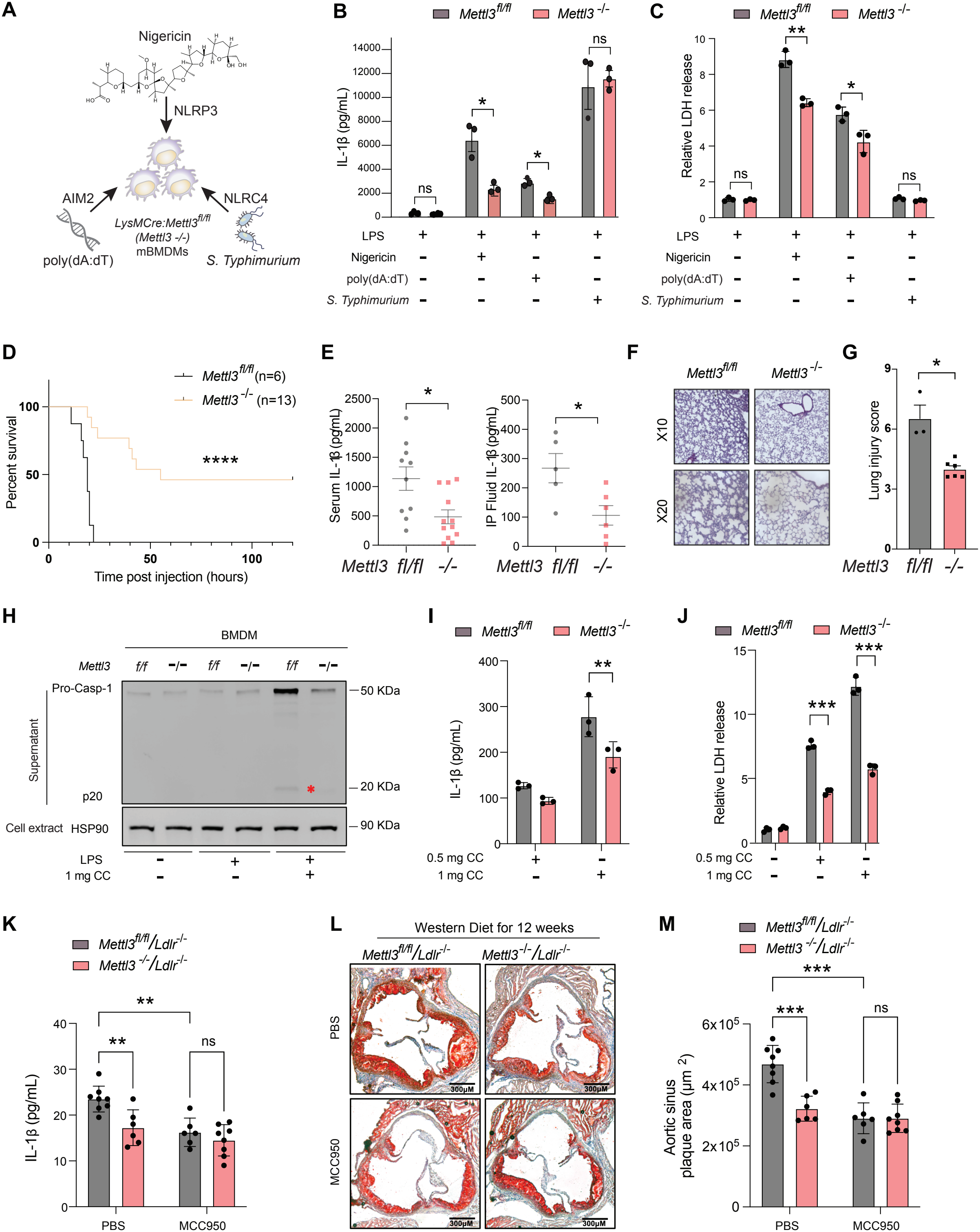
METTL3 regulates NLRP3 inflammasome activity *in vivo.* (**A**) Experimental design depicting the respective activating stimuli and corresponding inflammasomes in *Mettl3*-deficient (*Mettl3^−/−^*) and -sufficient (*Mettl3^fl/fl^*) mouse bone marrow-derived macrophages (mBMDMs). (**B, C**) Concentration of IL-1β (B) and lactate dehydrogenase (LDH) (C) released by *Mettl3^fl/fl^* and *Mettl3^−/−^* mBMDMs after treatment with lipopolysaccharide (LPS), LPS and Nigericin, poly(dA:dT) or *S*. Typhimurium. (**D**) Survival of *Mettl3^fl/fl^* (n=6) and *Mettl3^−/−^* (n=13) mice following intraperitoneal injection of LPS (18 mg/kg). **E**) Concentration of IL-1β in serum and intraperitoneal (IP) fluid from *Mettl3^fl/fl^* and *Mettl3^−/−^* mice 6 hours after LPS injection. (**F, G**) Representative lung sections from LPS-challenged *Mettl3^fl/fl^* and *Mettl3^−/−^* mice stained with hematoxylin and eosin (F) and respective lung injury score (G). **(H)** Western blot analysis of cleaved caspase-1 (p20) and HSP90 (loading control) in *Mettl3 ^fl/fl^* and *Mettl3^−/−^* mBMDMs following treatment with LPS and CC. **(I, J)** The levels of IL-1β (I) and LDH (J) released from LPS-primed *Mettl3^fl/fl^* and *Mettl3^−/−^* mBMDMs after CC stimulation. **(K)** Serum IL-1β levels in *Mettl3^−/−^* and littermate controls after intraperitoneal injection with MCC950 (10 mg/kg, three times per week) or PBS and fed with WD for 12 weeks (n=6 or 8 per group). **(L)** Representative Oil red O-stained sections of the aortic sinus from mice described in (K). **(M)** Quantification of atherosclerotic lesion size in each mouse from (K), based on serial cross-sections through the aortic sinus. All data derived from at least three independent experiments. Bar plots show mean ± SEM. *, *p* <0.05; **, *p* <0.01, *** *p* <0.001 and ****, *p* <0.0001 (unpaired two-tailed Student’s t-test (B, C, G and I) a two-sided log-rank test (F) or two-way ANOVA for multiple comparisons (I, J, K and M)). ns, not significant.

We focused on the NLRP3 inflammasome, which responds to a broad range of PAMPs and DAMPs and thus serves as a signaling hub in innate immunity and a key mediator of sterile inflammation and chronic disease [1–3]. In LPS-induced endotoxemia, a model commonly used to assess NLRP3-dependent systemic inflammation [27, 28], *Mettl3^-/-^* mice survival was significantly extended compared to that of *Mettl3^fl/fl^* mice following LPS-induced septic shock (**Figure 1D**). Increased survival was accompanied by a marked reduction in IL-1β levels in both serum and intraperitoneal fluid at 6 hours post LPS challenge (**Figure 1E**). This protection is likely mediated by reduced *NLRP3* expression as other key NF-κB-controlled genes including *IL-6* and *TNFα* were unchanged (**Figure S1F**). Histological analysis confirmed reduced lung injury in *Mettl3^-/-^* mice after LPS shock (**Figure 1F-G**). Together, these results indicate that myeloid-specific METTL3 ablation protects mice against NLRP3-mediated lethal endotoxemia in an acute inflammation model.

The NLRP3 inflammasome also drives chronic inflammation, including the pathogenesis of atherosclerosis [29]. To define the contribution of METTL3 to this process, we stimulated LPS-primed mBMDMs with cholesterol crystals (CC), which accumulate in subendothelial macrophages and activate NLRP3 inflammasome during atherosclerosis [30]. *Mettl3*^-/-^ macrophages showed reduced NLRP3 inflammasome activation in response to CC, with diminished caspase-1 cleavage and a significantly lower IL-1β and LDH release than *Mettl3^fl/fl^* controls in response to CC stimulation (**Figure 1H-J**). Because the low-density lipoprotein receptor (LDLR) clears LDL cholesterol from the bloodstream, its loss in mice causes hypercholesterolemia and atherosclerotic plaque formation, particularly during a high-fat, high-cholesterol Western diet (WD) [31]. We therefore generated *LysM-*Cre*:Mettl3^fl/fl^/Ldlr^-/-^* mice (designated *Mettl3^-/-^/Ldlr ^-/-^*) and littermate *Mettl3^fl/fl^/Ldlr^-/-^* controls, feeding both on a WD for 12 weeks (**Figure S2A-B**). Body weight and blood lipid levels, including cholesterol, triglycerides (TG), low-density lipoprotein (LDL), and high-density lipoprotein (HDL), did not change between *Mettl3^-/-^/Ldlr^-/-^* mice and *Mettl3^fl/fl^/Ldlr^-/-^* controls (**Figure S2C-D**). However, serum IL-1β levels were significantly reduced in *Mettl3^-/-^/Ldlr ^-/-^* mice (**Figure 1K**). Notably, these mice developed significantly smaller aortic root plaques than controls (**Figure 1L-M**). Immunofluorescence staining further revealed reduced macrophage infiltration and IL-1β production within these plaques (**Figures S2E** and **S2F**), indicating that METTL3 deficiency attenuates inflammation in atherosclerotic lesions.

To assess NLRP3 inflammasome activation directly within plaques, we used a FLICA probe that selectively binds to active caspase-1 and emits green fluorescence and observed a marked reduction in caspase-1 activity in plaques from *Mettl3^-/-^/Ldlr^-/-^* mice relative to controls (**Figure S2G**). Consistent with this, the NLRP3 inhibitor MCC950 significantly decreased aortic root plaque size in *Mettl3^fl/fl^/Ldlr^-/-^* mice (**Figure 1L-M**). Strikingly, myeloid-specific *Mettl3* depletion abrogated this therapeutic effect, as MCC950 failed to reduce serum IL-1β levels (**Figure 1K**) or plaque size (**Figure 1L-M**) in *Mettl3^-/-^/Ldlr^-/-^* mice. Collectively, these results indicate that METTL3 is required to sustain NLRP3 inflammasome-driven inflammation and underscore its critical role in promoting atherosclerosis *in vivo*.

### METTL3 regulates activation of the NLRP3 inflammasome in human macrophages

To test whether METTL3 controls NLRP3 inflammasome signaling in human cells, we used short hairpin RNAs (shRNAs) to deplete *METTL3* in THP-1-derived macrophages (**Figure 2A**), which significantly reduced m^6^A on poly-A-enriched RNAs (**Figure 2B**). Consistent with our mouse data, *METTL3* knockdown lowered NLRP3 mRNA and protein levels (**Figure S3A and S3B**) and compromised NLRP3 inflammasome activation, with decreased IL-1β and IL-18 secretion, reduced lytic cell death (LDH release), and diminished caspase-1 activity compared to control cells (**Figure 2C**). *METTL3*-deficient macrophages also formed fewer specks of apoptosis-associated speck-like protein containing a CARD (ASC), a hallmark of inflammasome assembly (**Figure 2D and 2E**). Conversely, overexpressing wild-type METTL3 significantly enhanced IL-1β and IL-18 secretion after inflammasome activation, whereas a catalytically-inactive METTL3 mutant did not (**Figure S3C and S3D**). Furthermore, ectopic expression of wild-type or catalytically-inactive METTL3 in *METTL3*-deficient THP-1 cells (**Figure 2F and S3E**) showed that only wild-type METTL3 restored IL-1β and IL-18 secretion following LPS priming and Nigericin treatment (**Figure 2G**). Thus, these findings demonstrate that the catalytic activity of METTL3 is required for proper NLRP3 inflammasome signalling in human macrophages.

**Figure 2.**
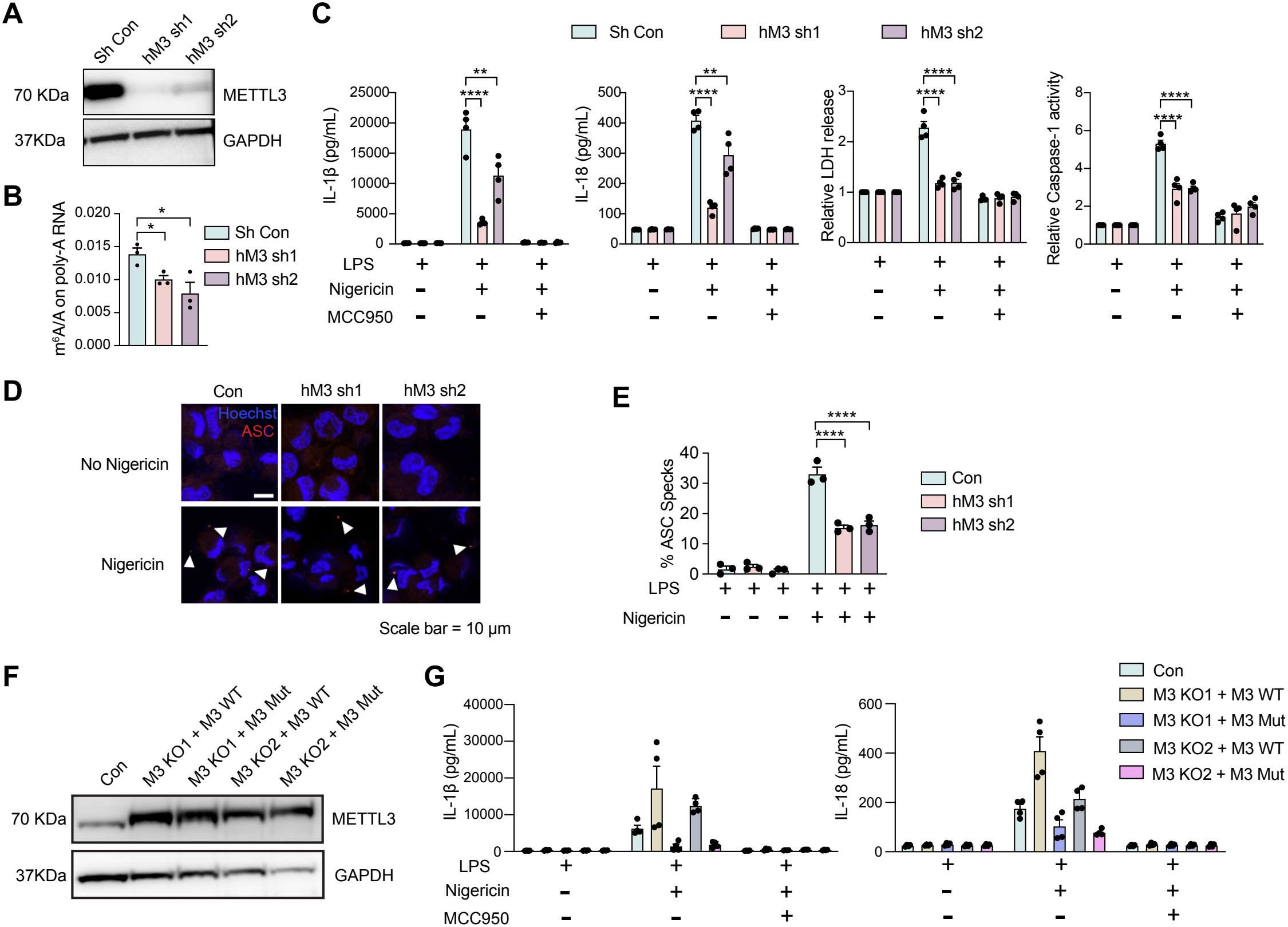
METTL3 regulates NLRP3 inflammasome activity in human THP-1-derived macrophages. (**A**) Western blot showing METTL3 and GAPDH protein levels in THP-1 cells transduced with control (sh Con) and METTL3-specific (hM3 sh1 and sh2) shRNAs. (**B**) m^6^A/A on polyadenylated RNAs from THP-1 cells transduced with sh Con, hM3 sh1 or hM3 sh2 measured by LC-MS/MS. (**C**) Concentrations of IL-1β and IL-18, LDH and caspase-1 activity in the supernatant of METTL3-depleted THP-1-derived macrophages. MCC950 was included as a control. (**D**) Immunofluorescence analysis of ASC speck formation (red) in wild-type and hM3 Sh1 and Sh2 transduced THP-1-derived macrophages left untreated (Media) or primed with LPS for 3 hours and stimulated with nigericin for 1 hour (Nigericin, 10μM). Arrowheads indicate ASC specks. Bars, 10 μm. (**E**) Quantification of the prevalence of ASC specks as a percentage of total cells (Hoechst). At least 100 cells from each genotype were assessed. (**F**) Western blot showing METTL3 and GAPDH protein levels in control and two THP-1 METTL3-KO cell lines (KO1 and KO2) transduced with vectors expressing either wild type (M3 WT) or catalytically inactive METTL3 (M3 Mut). (**G**) Concentrations of IL-1β and IL-18 released by METTL3-KO THP-1-derived macrophages rescued with wild-type or mutant METTL3 and stimulated with LPS and Nigericin. All data are from at least three independent experiments. Bar plots show mean ± SEM. **, *p* <0.01 and ****, *p* <0.0001 (one-way ANOVA with Dunnett’s multiple comparisons test).

### *NLRP3* is a direct target of METTL3

To understand how METTL3-mediated m^6^A methylation regulates NLRP3 inflammasome signalling, we sought to identify m^6^A-modified transcripts involved in this pathway. Canonical NLRP3 inflammasome activation involves two steps: priming and activation. Priming is typically induced by Toll-like receptor 4 stimulation with LPS, which transcriptionally upregulates key genes such as *IL1B* and *NLRP3* [32, 33]. We hypothesised that METTL3 shapes the fate of critical transcripts during priming through m^6^A-dependent mechanisms. To test this, we performed m^6^A methylated RNA immunoprecipitation sequencing (m^6^A-IP-Seq) alongside mRNA-Seq in LPS-treated and untreated THP-1-derived macrophages [34]. Consistent with previous reports [11, 34, 35], most m^6^A peaks predominantly overlapped coding sequences (CDS, ∼ 50%) (**Figure 3A**). Metagene profiles showed the typical enrichment of m^6^A sites preceding the stop codon (**Figure 3B**), and motif analysis identified the canonical DRACH consensus sequence (**Figure 3C**). In total, we identified 3492 m^6^A peaks across mRNAs transcribed from 2267 genes that were differentially expressed in response to LPS stimulation (**Table S1**). Gene Ontology (GO) analysis of upregulated m^6^A-modified transcripts revealed enrichment for pathways relevant to NLRP3 inflammasome signaling, including response to LPS, NF-κB signaling, and regulation of cytokine production (**Figure 3D**).

**Figure 3.**
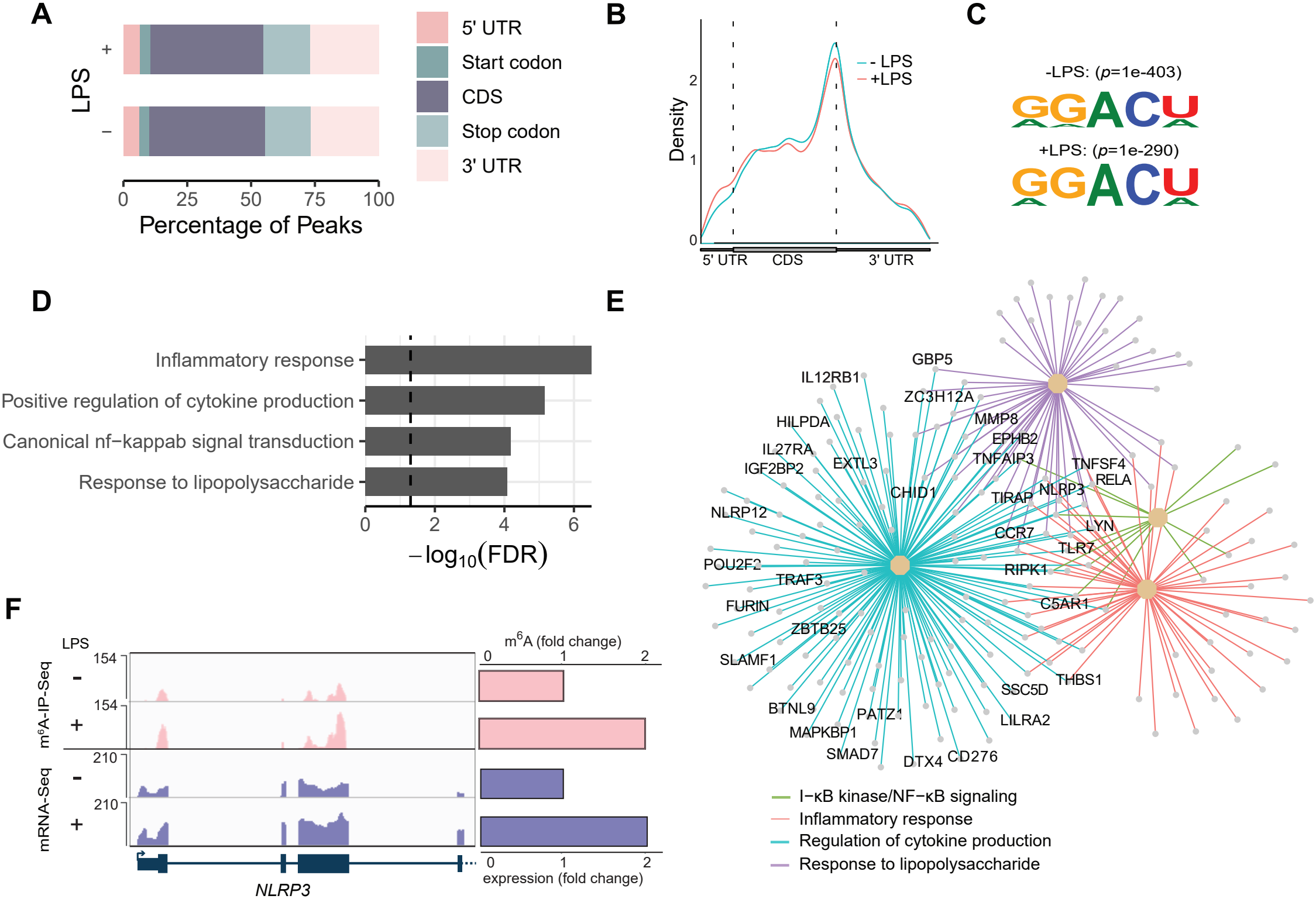
Transcriptome-wide mapping of m^6^A in THP-1-derived macrophages primed with LPS. (**A**) Percentage of m^6^A peaks in the transcript regions: coding sequence (CDS), 5′ untranslated region (5′ UTR), start and stop codons and 3′ untranslated region (3′ UTR). (**B**) Metagene profiles detailing m^6^A distribution along a normalised transcript and (**C**) top enriched sequence motifs identified by m^6^A-IP-Seq in THP-1-derived macrophages treated (+) or not treated (-) with LPS. (**D**) Gene Ontology (GO) analysis of transcripts with m^6^A which are upregulated following LPS priming in THP-1-derived macrophages. (**E**) GO enrichment map for transcripts with m^6^A which are upregulated following LPS priming in THP-1-derived macrophages. (**F**) Coverage plots of m^6^A-IP-Seq (top) and mRNA-Seq (bottom) for *NLRP3* in control (-) and LPS primed (+) THP-1-derived macrophages. m^6^A-IP-Seq tracks show the overlay of input and IP data, and coverage plots are displayed in BPM (bins per million reads, Bin size=1). mRNA-Seq coverage plots are displayed in RPKM (reads per kilobase per million reads).

Several genes previously implicated in NLRP3 inflammasome activation, including *RIPK1* and *GBP5* [36, 37], were both transcriptionally upregulated and m^6^A-methylated upon LPS priming (**Figure 3E**). Notably, *NLRP3* mRNA itself exhibited m^6^A peaks in exons 1 and 3, along with increased expression following priming (**Figure 3F**), suggesting that METTL3 may directly regulate *NLRP3* expression during priming through m^6^A methylation of *NLRP3* transcripts.

### METTL3-mediated m^6^A methylation facilitates *NLRP3* transcription and translation

Given that METTL3 depletion reduces *NLRP3* mRNA and protein levels (**Figure S3A and S3B**), we examined both transcriptional and post-transcriptional mechanisms to determine which govern m^6^A-dependent *NLRP3* expression. As m^6^A has been reported to regulate transcription [38–40], we first asked whether METTL3-mediated m^6^A methylation promotes *NLRP3* transcription. A previous study showed that H3K9me2 demethylation, which promotes active transcription, occurs when the nuclear m^6^A reader YTHDC1 recruits the H3K9me2 demethylase KDM3B to m^6^A-associated chromatin regions, and that METTL3 depletion increases global H3K9me2 levels, indicative of widespread transcriptional repression [39]. We did not observe such a global effect in THP-1 macrophages (**Figure 4A**), suggesting that METTL3 does not exert broad transcriptional control via the H3K9me2-YTHDC1-KDM3B-m^6^A axis in our system. Nevertheless, as only ∼20% of m^6^A-methylated genes are known to be regulated via this mechanism [39], we performed H3K9me2 chromatin immunoprecipitation (ChIP) followed by RT-qPCR to assess locus-specific changes. We found significantly increased H3K9me2 occupancy at the *NLRP3* locus in METTL3-depleted cells (**Figure 4B**) indicating transcriptional repression of *NLRP3* in the absence of METTL3.

**Figure 4.**
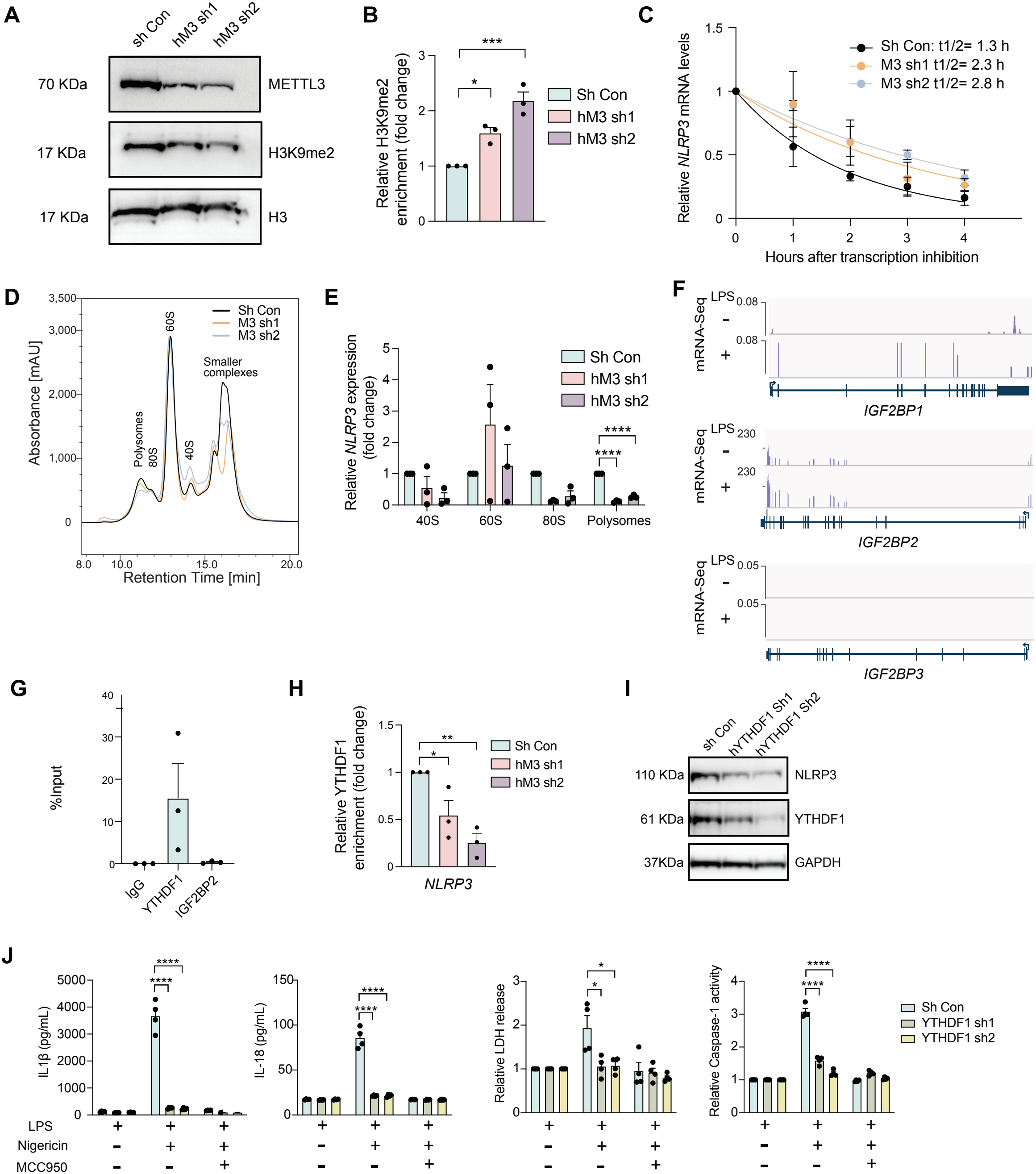
METTL3 regulates LRP3 transcription and translation via RNA m^6^A methylation but not the stability of NLRP3 mRNA. (**A**) Western blot showing METTL3, H3K9me2 and H3 protein levels from control (sh Con) and METTL3-depleted (hM3 sh1 and sh2) THP-1-derived macrophages primed with LPS. (**B**) H3K9me2 ChIP-qPCR showing levels of *NLRP3* bound to H3K9me2 in the same cells and treatment conditions as in (A). (**C**) mRNA half-life (t_1/2_) of *NLRP3* transcripts from control (sh Con) and METTL3-depleted (hM3 sh1 and sh2) THP-1-derived macrophages primed with LPS. (**D)** Polyribosome fractionation profiles from control (sh Con) and METTL3-depleted (hM3 sh1 and sh2) THP-1-derived macrophages primed with LPS. (**E**) The abundance of *NLRP3* in the ribosomal fractions from control (sh Con) and METTL3-depleted (hM3 sh1 and sh2) THP-1-derived macrophages primed with LPS. (**F**) *IGF2BP1, IGF2BP2* and *IGF2BP3* coverage plots of mRNA-Seq from control (-) and LPS primed (+) THP-1-derived macrophages. (**G**) IgG, YTHDF1 and IGF2BP2 *NLRP3* RIP-qPCR in THP-1-derived macrophages. (**H**) Relative enrichment of YTHDF1 on NLRP3 in indicated cells as measured by RIP-qPCR. **(I**) Western blot showing NLRP3, YTHDF1 and GAPDH protein levels in control (sh Con) and YTHDF1-depleted (hYTHDF1 sh1 and sh2) THP-1-derived macrophages primed with LPS. (**J**) Concentrations of IL-1β, IL-18, LDH and Caspase-1 activity in the supernatant of YTHDF1-depleted THP-1-derived macrophages stimulated with LPS and Nigericin. MCC950 was included as a control. All data are from at least three independent experiments. Bar plots show mean ± SEM. *, *p* <0.05; **, *p* <0.01; ***, *p* <0.001 and ****, *p* <0.0001 (one-way ANOVA with Dunnett’s multiple comparisons test).

Since m^6^A can also regulate mRNA degradation [41, 42] and translational efficiency [43–46], we next assessed the post-transcriptional fate of *NLRP3* transcripts. METTL3 depletion did not destabilise NLRP3 mRNA, instead its half-life increased in METTL3 knockdown cells (**Figure 4C**). Enhanced transcript stability alone cannot, therefore, account for the reduced NLRP3 protein levels observed in METTL3-depleted macrophages (**Figure S3B**). Moreover, polysome profiling revealed that METTL3-defficient cells displayed an altered polysomes profile (**Figure 4D**) consistent with global translational repression. *NLRP3* transcripts were significantly depleted from polysomal fractions in LPS-primed *METTL3*-depleted macrophages relative to controls (**Figure 4E**), indicating impaired active translation. The combination of increased mRNA stability but reduced protein output is consistent with the known coupling between mRNA decay and translation, wherein impaired translation often correlates with reduced mRNA turnover, extending transcript persistence before degradation [47, 48]. This observation also aligns with a report showing that coding region m^6^A-mediated decay depends on translation, whereby less efficient mRNA translation generally promotes stabilisation of transcripts bearing m^6^A in the coding region [49]. Together, these data indicate that METTL3 contributes to NLRP3 protein output through translational regulation rather than by modulating transcript stability.

The m^6^A readers YTHDF1 and IGF2BPs are known to enhance the translation of m^6^A-methylated transcripts in various contexts [14, 45]. Among the three IGF2BPs, only IGF2BP2 was expressed in THP-1-derived macrophages (**Figure 4F**). To assess their role in NLRP3 translation, we performed RNA immunoprecipitation (RIP) followed by RT-qPCR and found that more *NLRP3* transcript was bound by YTHDF1 than by IGFBP2 in LPS-primed macrophages (**Figure 4G**). METTL3-depletion significantly reduced the amount of *NLRP3* mRNAs bound to YTHDF1 relative to control cells (**Figure 4H**). Depletion of YTHDF1 markedly lowered NLRP3 protein levels in THP-1-derived-macrophages (**Figure 4I**). Functionally, YTHDF1-depleted macrophages showed significantly reduced IL-1β and IL-18 secretion levels, LDH release, and caspase-1 activity in response to LPS and Nigericin, closely mirroring METTL3-depleted cells (**Figure 4J**). These findings support a model in which METTL3 promotes NLRP3 inflammasome activation by installing m^6^A on *NLRP3* transcripts, which YTHDF1 recognises to facilitate efficient translation and downstream inflammasome signaling.

### The m^6^A epitranscriptomic landscape of LPS priming is partially conserved between human and mouse macrophages

Having established that METTL3 controls NLRP3 inflammasome activation in both mouse (**Figures 1**) and human (**Figure 2-4**), we next explored whether specific methylated transcripts were conserved, a distinction with important implications for translating findings from mouse models to human disease. To address this, we compared our m^6^A-IP-Seq dataset from LPS-primed THP-1-derived macrophages with a published dataset from mBMDMs [50].

At the global level, we identified 7100 m^6^A-bearing transcripts in human and 2883 in mice, with 2284 shared m^6^A-modified transcripts (**Figure 5A**). GO analysis of the shared targets showed enrichment for core innate immune signaling terms indicating that m^6^A modification of central inflammatory regulators is conserved in human and mouse (**Figure S4A**). Consistent with this, *NLRP3* was identified as an m^6^A-modified transcript in both species, confirming that m^6^A modification of the NLRP3 sensor itself is conserved (**Figure 5B**).

**Figure 5.**
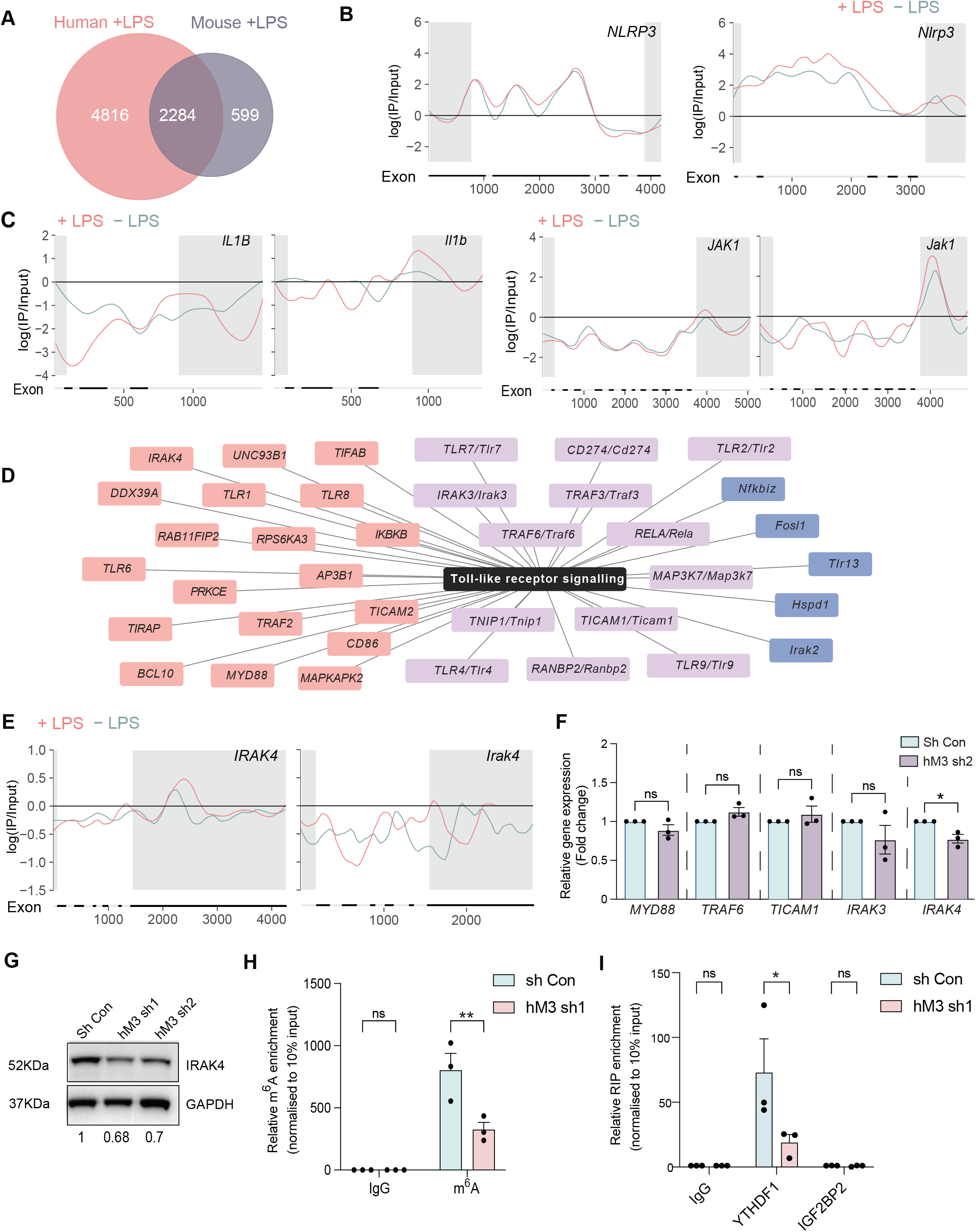
Conserved and divergent features in the LPS-induced m6A landscape in human and mouse macrophages. (A) Venn diagram of the number of genes with at least one m6A peak in human and mouse macrophages stimulated with LPS. (B) Smoothed lineplots of the log ratio of read coverage across human NLRP3 (left) and mouse Nlrp3 (right) from m6A-IP-Seq immunoprecipitation (IP) versus input control (offset with +1 to avoid possible division by zero). The x-axis represents the nucleotide position (5′ to 3′) along the mature mRNA transcript. Exon annotations are shown along the x-axis, by alternately-coloured lines in light grey and black. The light grey shaded regions indicate untranslated regions of the mRNA. A horizontal line is drawn at y=0, where IP and input are equal. (C) Smoothed lineplots of the log ratio of read coverage across human IL1B, mouse Il1b, human JAK1, and mouse Jak1. Details of the plot are per B. (D) Map of m6A methylated genes in human and mouse macrophages stimulated with LPS in the “Toll-like receptor signaling pathway” ontology. Orange, blue, and purple nodes represent genes with m6A in human only, mouse only, and both species, respectively. Human and mouse ontologies were acquired from AmiGO and merged. (E) Smoothed lineplots of the log ratio of read coverage across human IRAK4 and mouse Irak4. Details of the plot are per B. (F) Relative gene expression of m6A methylated genes as measured by qRT-PCR in LPS-stimulated THP-1-derived macrophage upon METTL3 knockdown using shRNA versus control shRNA. (G) Western blot showing levels of IRAKM in LPS-stimulated THP-1-derived macrophages transduced with control (sh Con) and METTL3-specific (hM3 sh1 and sh2) shRNAs. (H) m6A-IP-qPCR showing m6A enrichment to IRAK4 transcripts in LPS-treated THP-1-derived macrophages transduced with control (sh Con) and METTL3-specific (hM3 sh1) shRNA. (I) Relative enrichment of YTHDF1 and IGF2BP2 on IRAK4 in LPS-treated THP-1-derived macrophages as measured by RIP-qPCR. All data are from three independent experiments. Plots show mean ± SEM. *, p <0.05 and (unpaired two-tailed Student’s t-test). ns, not significant.

Beyond the conserved sensor, the wider program diverged. Most strikingly, *Il1b* was among the m^6^A-modifed transcripts in mBMDMs as recently reported by Fu *et al.*, [23] but was not identified as an m^6^A target in LPS-primed human macrophages, with no significant enrichment above input at the *IL1B* locus in LPS-primed human macrophages (**Figure 5C**). This divergence extended to upstream regulators of the priming pathway: *JAK1*, previously identified as the initiating m^6^A target of the JAK1-STAT3-CEBPB circuit driving *Nlrp3* and *Il1b* expression in mouse macrophages [23], was not m^6^A-modified in human macrophages (**Figure 5C**), suggesting that this circuit is not regulated through m^6^A in human cells.

We further examined which toll-like receptor (TLR) regulators upstream of NLRP3 could be regulated via METTL3-mediated m^6^A in LPS-primed human THP-1-derived macrophages (**Figure 5D**). Of the seven previously examined by Tong *et al*. in mice [50], five (*MYD88*, *TRAF6*, *TICAM1*, *IRAK3* and *IRAK4*) were m^6^A-methylated in human cells (**Figure 5D-E, Figure S4B**). Notably, only the kinase *IRAK4*, a positive regulator of NLRP3 inflammasome signalling [51], was significantly reduced upon *METTL3* knockdown (**Figure 5F)**, whereas no effect was observed by Tong *et al.* in mice. The remainder, including the negative regulator *IRAK3,* previously reported to be downregulated via m^6^A-mediated degradation in LPS-treated mouse macrophages was not significantly changed in mRNA levels (**Figure 5F**). In addition, IRAK4 protein levels decreased following METTL3 knockdown in human cells (**Figure 5G**). De-enrichment of m^6^A on *IRAK4* mRNA (**Figure 5H**), alongside decreased YTHDF1 binding to *IRAK4* (**Figure 5I**) following METTL3 depletion, supports an m^6^A-dependent regulation of IRAK4 translation.

Together, these data establish that m^6^A regulation of *NLRP3* is a conserved feature of macrophage inflammasome priming, whereas the broader network (including *IL1B/Il1b, JAK1/Jak1,* and *IRAK4/Irak4)* differs between human and mouse cells. These species-level differences are an important consideration when evaluating m^6^A-directed therapies for inflammasome-driven disease and argue for validating such strategies directly in human cells.

### Pharmacological inhibition of METTL3 impairs NLRP3 inflammasome signaling

To build on these findings and strengthen their translational relevance, we asked whether pharmacological inhibition of METTL3 could modulate NLRP3 inflammasome activity. Treating THP-1-derived macrophages with STM2457, a selective METTL3 catalytic inhibitor [52], before NLRP3 activation, significantly reduced IL-1β and IL-18 secretion, LDH release and caspase-1 activity in response to LPS and Nigericin (**Figure 6A**), recapitulating the effect of METTL3 genetic depletion. Similar inhibition was seen in mBMDMs and in human peripheral blood mononuclear cells (PBMCs) from three healthy donors (**Figure 6B-C** and **S5A**). By contrast, the inactive analogue STM2120 had no effect (**Figure 6A**), confirming the specificity of METTL3 inhibition. These results underscore the critical role of METTL3 methyltransferase activity in promoting NLRP3 inflammasome activity.

**Figure 6.**
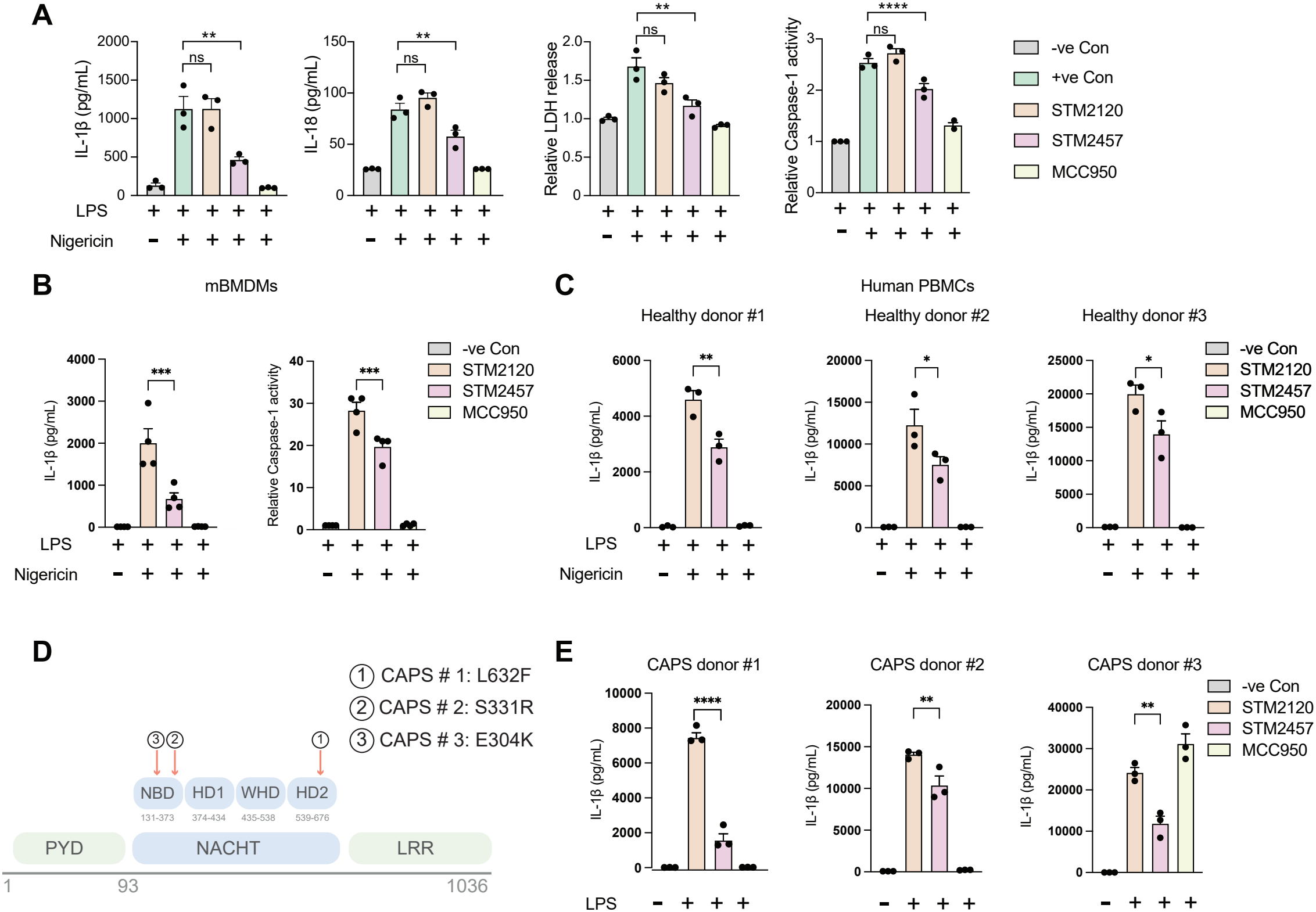
Pharmacological inhibition of METTL3 impairs NLRP3 inflammasome activity. **(A)** Inflammasome activation readouts as measured for THP-1-derived macrophages pre-treated with DMSO (Con), STM2120 (inactive analogue), STM2457 (METTL3 inhibitor) and MCC950 (NLRP3 inhibitor) followed by stimulation with LPS and Nigericin. (**B, C**) Concentration of IL-1β and caspase-1 activity in the media of mBMDMs (B) and healthy human peripheral blood mononuclear cells (PBMCs) (C) pre-treated with STM2120, STM2457, or MCC950 and stimulated with LPS and Nigericin. (**D**) Diagram indicating the location of NLRP3 mutations causing Cryopyrin Associated Periodic Syndrome (CAPS) in patients tested in this study. (**E**) Concentration of IL-1β in culture media of PBMCs isolated from CAPS patients pre-treated with STM2120, STM2457 or MCC950 followed by LPS stimulation. In (B) and (E) all experiments were performed in technical triplicates for each individual donor. Bar plots show mean ± SEM. *, *p* <0.05; **, *p* <0.01; ***, *p* <0.001 and ****, *p* <0.0001 (one-way ANOVA with Dunnett’s multiple comparisons test). ns, not significant.

We next investigated the therapeutic potential of METTL3 inhibition in Cryopyrin Associated Periodic Syndrome (CAPS), a genetic autoinflammatory condition caused by gain-of-function NLRP3 mutations which drive inflammasome hyperactivation and IL-1β-mediated systemic inflammation [53–55]. Certain CAPS-associated mutations respond poorly to direct NLRP3 inhibitors such as MCC950 [53, 56]. We therefore determined whether targeting METTL3 could offer an alternative approach that acts upstream of NLRP3, thereby circumventing the limitations of direct NLRP3 inhibition. Because gain-of-function mutations render PBMCs from CAPS patients responsive to a priming signal alone, LPS stimulation is sufficient to trigger NLRP3 inflammasome activation without an additional activating signal. Pre-treatment with STM2457, but not the inactive analogue STM2120, significantly reduced LPS-induced IL-1β secretion, caspase-1 activity and LDH release in these cells (**Figure 6D-E, S5B**). While PBMCs from CAPS donors generally responded strongly to the NLRP3 inhibitor shown through suppressed hyperactivation, an exception was from donor #3, which has the E304K mutation adjacent to the L305P mutation known to disrupt MCC950 binding [56] that did not respond to MCC950 but responded effectively to STM2457 (**Figure 6E and S6B**).

Overall, these findings demonstrate that pharmacological inhibition of METTL3’s catalytic activity attenuates NLRP3 activity in both healthy and disease settings. METTL3 inhibition may therefore represent a therapeutic strategy to mitigate NLRP3 inflammasome hyperactivity, and an alternative worth exploring for CAPS patients harbouring mutations that render conventional NLRP3 inhibitors ineffective.

## Discussion

Previous studies have reported the involvement of METTL3 in pathological conditions through its ability to enhance NLRP3 inflammasome signalling in mice [20–23]. In line with these studies, our work demonstrates that METTL3 is essential for proper NLRP3 inflammasome signalling in both acute and chronic settings that model human disease. Our study identifies METTL3 as a key epitranscriptomic regulator of NLRP3 inflammasome activity in myeloid cells, such as those involved in atherosclerotic plaque formation. While pharmacological inhibition of NLRP3 with MCC950 reduced IL-1β levels and atherosclerotic plaque size in control mice, these effects were completely abrogated in *Mettl3^-/-^/Ldlr^-/-^* mice, indicating that METTL3 depletion alone is sufficient to suppress NLRP3-driven inflammation *in vivo*. These findings suggest that MCC950’s efficacy depends on functional METTL3, which may sustain the levels of key proteins such as NLRP3 itself via m^6^A RNA methylation, thereby promoting inflammasome activity. Together, these results highlight METTL3 as a critical modulator of inflammasome-driven chronic inflammation and a potential therapeutic target in diseases such as atherosclerosis.

Our discovery offers key insights into how *NLRP3* expression is maintained post-transcriptionally following priming by stimuli such as LPS and thereby enabling subsequent inflammasome activation in human cells. Earlier studies established that NLRP3 expression is induced by transcription activators such as NFκB [32, 57], and post-translational modifications enhance NLRP3 protein levels following LPS priming [58, 59]. Our findings add a new dimension to this regulatory landscape by identifying m^6^A methylation as an essential regulatory layer between transcriptional and post-translational processes, sustaining elevated NLRP3 levels following the priming step.

Notably, our findings are consistent with an independent study in mice by Fu *et al*. published while our manuscript was in preparation [23]. Their work established a critical role for METTL3 in installing m^6^A on nascent RNA to facilitate *Nlrp3* and *Il1β* transcription and to maintain their translation via YTHDF1. Our work extends this by demonstrating a conserved role for METTL3-mediated m⁶A in coordinating NLRP3 transcription and translation in human cells. Importantly, the two species diverge, *IL1B/Il1b* and *JAK1*/*Jak1* expression is regulated by METTL3-mediated m^6^A in mouse but not in human macrophages (**Figure 5C**). Thus, the exact mechanisms by which m⁶A directly supports NLRP3 inflammasome signaling appears to differ between humans and mice.

Our analysis of TLR-induced genes upstream of *NLRP3* identified *IRAK4* as a positive regulator of *NLRP3* inflammasome signalling that has not previously been reported as a target of METTL3-mediated m⁶A regulation in LPS-primed human macrophages. While *Irak4* is also m⁶A-modified in mouse macrophages, METTL3 depletion does not alter its expression in mouse LPS-treated RAW264.7 cells [50], suggesting that METTL3-dependent regulation of *IRAK4*/*Irak4* expression is species-specific. In mouse macrophages, *Irak3* (also known as *Irakm*), a negative regulator of TLR signalling, has been reported as a direct target of m^6^A mediated degradation [50]. Loss of METTL3 therefore stabilises *Irak3,* increasing IRAK3 protein levels and dampening TLR-driven inflammatory response [50]. Notably, this mechanism of inflammatory response signalling does not apply to human as there was no significant difference in *IRAK3* expression in LPS-treated human THP-1-derived macrophages following *METTL3* knockdown (**Figure 5F**), though the gene is indeed methylated (**Figure S4B**).

Extending our study to a relevant human disease model, we further demonstrate that pharmacological inhibition of METTL3 by STM2457 reduces IL-1β secretion in PBMCs of patients with CAPS, including in a donor whose mutation confers resistance to MCC950. A key feature of this effect is that it is indirect; in human macrophages, *IL1B* is not itself m^6^A-methylated, while its transcription during priming is driven by NF-kB and its protein output depends on caspase-1-mediated maturation. METTL3 inhibition therefore lowers IL-1β not by suppressing *IL1B* transcription, but by limiting *NLRP3* transcription (via H3K9me2) and translation during priming, which impairs inflammasome assembly, caspase-1 activation, and IL-1β maturation. This indirect mechanism has important therapeutic implications because METTL3 inhibition may provide a therapeutic alternative to IL-1 antagonists, including canakinumab and anakinra. By targeting upstream regulation of the NLRP3 inflammasome rather than chronically blocking IL-1 signalling, this approach may reduce the risk of sustained immunosuppression while retaining anti-inflammatory efficacy. However, the broader pleiotropic effects of METTL3 inhibition remain to be defined, and selectively targeting m⁶A-modified regulators of inflammation may offer a more precise alternative to global inhibition of the m⁶A machinery. These considerations, together with the substantial species-specific differences in m⁶A-mediated pathway regulation highlighted here, underscore the importance of defining and validating candidate therapeutic targets directly in human cells.

Overall, our study places m^6^A-mediated regulation of gene expression at the centre of immunity and brings forward the differences in m^6^A-mediated regulation of human and mouse NLRP3 inflammasome signalling. Our work highlights the need for human-centric approaches, rather than relying on mouse studies, in developing m⁶A-targeted therapies, enabling the identification of the clinically relevant pathways with the greatest potential for therapeutic translation.

## Methods

### Animal

Conditional knockout mice for METTL3 were generated by inserting two loxP sites in introns 1 and 11 using CRISPR-Cas9 genome editing. Floxed *METTL3* (*Mettl3^fl/fl^*) mice were subsequently crossed with *LysM*-Cre mice to obtain myeloid-specific METTL3 conditional knockout (*LysM*-Cre:*Mettl3^fl/fl^*) line designated *Mettl3^-/-^*, as described previously [50]. To generate mice with both myeloid-specific METTL3 deletion and LDL receptor deficiency, *LysM*-Cre:*Mettl3^fl/fl^* mice were further crossed with *Ldlr^-/-^* mice, yielding *LysM-Cre*:*Mettl3^fl/fl^/Ldlr^-/-^,* designated *Mettl3^-/-^/Ldlr^-/-^. Mettl3^fl/fl^*/*Ldlr^-/-^* littermates were used as controls. All knockout and control mice were littermates and co-housed throughout the experimental procedures.

Mice were bred and maintained under pathogen-free (SPF) conditions. All animal procedures were performed under protocols approved by the Institutional Animal Care and Use Committee (IACUC) of Tianjin Medical University (Protocol number: TMUaMEC 2022021), and the Ethics Committee of the Institutes of Biomedical Sciences (IBS), Fudan University (Protocol number: DSF-2020–066). Experiments using wild type C57BL/6 mice were performed under protocols approved by the Sydney Local Health District Animal Welfare Committee (Protocol number: 2021/010).

### LPS-induced endotoxaemia mouse model

*Mettl3^fl/fl^* or *LysM*-Cre:*Mettl3^fl/fl^* (*Mettl3^-/-^*) mice were intraperitoneally injected with 18 mg/kg LPS (Sigma) or PBS (vehicle control). For survival experiments, mice were monitored up to 5 days in accordance with ethics protocols. For IL-1β measurements, mice were culled 6 hours after injection of 18 mg/kg LPS and both serum and intraperitoneal fluid were harvested. IL-1β was quantified using the mouse IL-1β ELISA kit (Hangzhou Multi Sciences (Lianke) Biotech, Co.) following manufacturers’ instructions. For lung histopathological injury assessment, lung tissues were stained with hematoxylin and eosin and injury score was determined as described in [60].

### Analysis of atherosclerosis development *in vivo*

*LysM-*Cre*:Mettl3^fl/fl^/Ldlr^-/-^* mice and littermate controls were fed a Western diet (WD; 21% [w/w) fat and 0.15% [w/w) cholesterol; SYSE Bio, D120795) for 12 weeks, starting at 8 weeks of age. The NLRP3 inflammasome inhibitor MCC950 (Selleck) was diluted in PBS and intraperitoneally injected at a dose of 10 mg/kg, three times per week throughout the WD feeding period. Control mice received PBS injections. At the end of the treatment, mice were sacrificed, perfused intracardially with PBS followed by 4% formalin. Serum was collected by centrifugation at 2,000 × *g* for 10 minutes and stored at −80°C for future analysis. Hearts were fixed in 4% paraformaldehyde (PFA) for 24 hours, embedded in OCT medium at 4 °C for another 24 hours, and then frozen. Serial cryosections (10 μm thick) were collected throughout the aortic sinus. Ten serial sections were stained with Oil red O to assess atherosclerotic plaque formation, and plaque areas were quantified using ImageJ 2.0 software.

### Immunofluorescence staining in atherosclerotic plaques

Frozen heart sections were permeabilised and blocked with 3% bovine serum albumin (BSA) + 0.3% Triton in PBS for 1 hour, followed by overnight incubation at 4 °C with primary antibodies against CD68 (Bio-Rad) or IL-1β (Thermo). After washing three times with PBS, the sections were incubated with a secondary antibody (Invitrogen) for 1 hour at room temperature. For detection of active caspase1, unfixed hearts were embedded in OCT, and then frozen and sectioned at 10 μm thickness throughout the aortic sinus. Frozen sections were stained using a fluorescent probe specific for active caspase1 (FAM-YVAD-FMK, ImmunoChemistry Technologies) according to the manufacturer’s instructions. Nuclear staining was stained with 4,6-diamidino-2-phenylindole (DAPI; Sigma). Fluorescence images were captured with a Leica fluorescence optical microscope and analysed using ImageJ 2.0 software.

### Isolation and culture of mouse and human macrophages

Bone marrow was harvested from tibia, femur and spine of C57BL/6 mice using mortar and pestle in PBS supplemented with 2% (v/v) FCS (Hyclone, GE Healthcare) as previously described [61]. To generate mBMDMs 10 x 10^6^ cells were seeded in a 10 cm dish with 10 mL of macrophage differentiation media (DMEM (Gibco) prepared with 10% (v/v) FCS, 1% penicillin / streptomycin (Gibco), supplemented with 20% (v/v) L929 conditioned media) and incubated for 7 days at 37 °C, 5% CO_2_.

To differentiate human THP-1 monocytes into macrophages, cells were stimulated with 50 nM Phorbol 12-myristate 13-acetate (PMA) (Sigma) for 72 hours. In addition, fresh blood obtained from healthy donors or CAPS patients was diluted 2-fold in 1X PBS and carefully overlayed on top of Ficoll-Paque (Sigma) in a conical tube. Samples were then centrifuged at 350 x *g* for 35 minutes at 22 °C, brake off. After centrifugation, the mononuclear cell layer was transferred to a sterile tube and washed twice with 1X PBS. Human PBMCs were maintained in RPMI (Gibco) supplemented with 10% (v/v) heat-inactivated FCS (HyClone, GE Healthcare) and 0.1 mg/mL penicillin and streptomycin (Gibco) at 37 °C, 5% CO_2_. Blood samples were obtained with informed consent and ethics approval from the Sydney Local Health District Ethics Review Committee (Protocol numbers: X20-0396 & 2020/ETH02287 and 2021/STE02962).

### Generation of *METTL3* and *YTHDF1* knockdown cell lines

Stable gene knockdown of *METTL3* and *YTHDF1* in THP-1 cells was achieved by lentiviral transduction of the pLKO.1 construct containing specific short hairpin RNAs. The sequences are listed in Table S2. Transduced cells were subjected to selection by culture in 0.6 μg/mL puromycin for 7 days. Knockdown was confirmed by western blotting.

### Generation of METTL3 knockout cell lines

A THP-1 stably expressing Cas9 line was first created by transduction with lentivirus packaged with the Lenti-Cas9-Blast vector (52962, Addgene). Transduced cells were then selected with 20 μg /mL blasticidin for approximately 2 weeks to achieve stable integration. Next, THP-1-Cas9 cells were nucleofected with the pLKO.1-puro-mCherry U6 vector carrying a METTL3-sgRNA or a non-targeting single guide RNA (**Table S2**) using the human monocyte Nucleofector Kit (Lonza) as per manufacturer’s instructions. mCherry positive cells were single cell sorted using a BD Influx cell sorter (BD Biosciences) in 96 well plates and expanded under blasticidin and puromycin selection. METTL3 knockout was confirmed by western blot.

### METTL3 overexpression experiments

Cells were transduced with FUW overexpression lentiviral plasmids encoding human METTL3 wild type or a catalytically inactive version of human METTL3 mutagenised at position D394A and W397A. METTL3 overexpression was confirmed by western blot.

### Inflammasome activation

To activate the NLRP3 inflammasome with LPS and nigericin, cells were primed with 500 ng/mL LPS (*E. coli* O111:B4, Sigma) for 3 hours at 37 °C, 5% CO_2_, and then stimulated with 20 μM Nigericin (Enzo Life Sciences) at 37 °C, 5% CO_2_ for 60 to 90 minutes (aiming to observe more than 50% pyroptosis under the microscope). To activate the NLRP3 inflammasome with cholesterol crystals (CC), cells were treated with CC at 37°C in a 5% CO_2_ incubator for 8 hours. For the preparation of CC, cholesterol was first dissolved in 95% ethanol at 60 °C and then allowed to crystallize by gradual cooling. The resulting crystals were collected by filtration and subsequently ground using a tissue homogenizer to achieve a particle size range of 1–10 µm. When using pharmacological inhibitors, cells were pre-treated with 5 μM MCC950 (NLRP3 inhibitor, Cayman Chemical), 10 μM STM2457 (METTL3 inhibitor, STORM Therapeutics), or 10 μM STM2120 (analogue inactive compound, STORM Therapeutics) for 2 hours prior to Nigericin stimulation. To activate the AIM2 inflammasome, cells were transfected with 2.5 μg of poly(dA:dT) (tlrl-patn, Invivogen) using the Xfect transfection kit (Clontech) following the manufacturer’s instructions. Cells were incubated at 37°C, 5% CO_2_ for 2-3 hours (aiming to observe more than 50% pyroptosis under the microscope). To activate the NLRC4 using *Salmonella Typhimurium,* cells were infected at a multiplicity-of-infection of 5 and incubated at 37°C, 5% CO_2_ for 2-4 hours (aiming to observe more than 50% pyroptosis under the microscope). Cell culture supernatants and cell lysates were collected for cytokine, lactate dehydrogenase (LDH), ECaspase-1 Glo assays (Promega), pro-caspase-1/p20 western blot analyses and RNA extraction. In general, experiments were performed by seeding 50 – 100 x 10^3^ cells in 100 μL of culture media in 96 well plates, except for experiments to collect RNA and protein that were scaled up to 6 well plates containing 1-1.5 x 10^6^ cells in 2 mL of media.

### Cytokine analyses

Mouse IL-1β was measured using an ELISA kit (Hangzhou Multi Sciences (Lianke) Biotech, Co.) following manufacturers’ instructions. Human IL-1β and IL-18 levels were measured by cytokine bead array (LEGENDPlex™ Human Cytokine Panel 2 Mix and Match Panel kit, BioLegend) according to the manufacturer’s instructions. Flow cytometry acquisition was performed using a FACSFortessa or FACSFortessa X-20 (BD Biosciences). Data were analysed using FlowJo v10 software (BD Biosciences). Cytokine concentrations were determined by comparison to an IL-1β/IL-18 standard curve generated using Prism 9.0 (Graphpad).

### Caspase-1 assays

Caspase-1 activity in culture media was measured using the Caspase-Glo 1 Inflammasome Assay Kit (Promega) following the manufacturer’s instructions or by caspase-1 immunoblotting as previously described [62].

### LDH assay

Levels of lactate dehydrogenase released by cells were measured using the LDH Cytotoxicity WST Assay kit (Enzo Life Sciences) or the CYQUANT LDH Cytotoxicity Assay (Invitrogen) according to the manufacturer’s instructions.

### ASC Specks visualization and measurement

To visualize ASC speck formation, THP-1 differentiated macrophages were pre-treated with VX-765 (HY-13205, MedChemExpress) 1 hour prior to stimulation. Samples were washed three times with PBS and fixed with 4% PFA (043368-9M, Thermo Fisher Scientific) at room temperature for 15 min, followed by blocking in 5% bovine serum albumin (A7030, Sigma-Aldrich) supplemented with 0.1% saponin (47036, Sigma-Aldrich) for 1 hour. Cells were incubated with a mouse anti-ASC antibody (1:250 dilution; 04147, Sigma-Aldrich) overnight at 4°C, followed by an anti-mouse secondary Rhodamine red antibody (1:500 dilution; 115295146, Jackson ImmunoResearch) and Hoechst 33342 Solution (1:1000 dilution; 62249, Thermo Fisher Scientific). Cells were counterstained in ProLong Gold (P36930, Thermo Fisher Scientific). Speck staining was visualised, counted, and imaged using a Zeiss LSM800 with Airyscan.

### RNA extraction

For m^6^A-IP-Seq and RNA-Seq, RNA was extracted using the RNeasy Mini Kit (Qiagen). For other assays, RNA was extracted using TRIzol reagent (Invitrogen) following the manufacturer’s instructions. Following extraction, RNA was DNAse-treated with TURBO DNAse (Invitrogen). RNA was quantified by NanoDrop spectrophotometry or Qubit Fluorometric quantitation (Invitrogen).

### RT-qPCR

cDNA synthesis was performed using iScript Reverse Transcription Supermix for RT-qPCR (Bio-Rad) following manufacturer’s instructions. cDNA was then diluted 1:10 in nuclease-free water. RT-qPCR was performed using 2 μL of cDNA, 1X SensiFAST SYBR No-ROX Kit (Bioline) and 0.3 μM of forward and reverse primers. Samples were amplified and analysed using the LightCycler 480 Instrument II (Roche), using the following cycling conditions: 95°C for 3 minutes (initial denaturation), followed by 40 cycles of 95 °C for 10 seconds (denaturation), 60 °C for 30 seconds (annealing), 72 °C for 20 seconds (extension). Primers are listed in Table S2.

### Antibodies

For western blotting: anti-METTL3 (ab195352, Abcam), anti-NLRP3 (15101, Cell Signaling Technology), anti-GAPDH (ab8245, Abcam), anti H3 (ab1701, Abcam), anti-YTHDF1 (ab99080, Abcam), anti-CASPASE-1 (p20) mouse (AG-208-0042-C100, Adipogen), anti-ACTIN (A00702, Genscript), anti-HSP90 (#4874, CST). For m^6^A-IP-Seq: anti-N 6-methyl adenosine (ABE572, Merck). For ChIP: anti-H3K9me2 (ab1220, Abcam). For RIP: anti-YTHDF1 (1749-1-AP, Protein Tech), anti-IGF2BP2 (14672, Cell Signaling Technology), Normal rabbit IgG (12-370, Merck). For immunofluorescence: anti-CD68 (MCA1957, Bio-Rad), anti-IL-1β (p420B, Thermo).

### m^6^A quantification by mass spectrometry

Quantification of RNA m^6^A by LC-MS/MS was performed as described previously [34]. Briefly, mRNA was isolated using the Magnetic mRNA Isolation Kit (New England Biolabs), followed by rRNA depletion using the RiboMinus Eukaryote System v2 (Invitrogen) as per manufacturer’s instructions. mRNA was digested with 1 U nuclease P1 (Sigma) at 37 °C for 2 hours, followed by the addition of 1 M NH_4_HCO_3_ and 1 U of alkaline phosphatase (Sigma). The solution was incubated at 37 °C for 2 hours, centrifugated at 13000 g for 10 minutes at 37°C, and then the solution was injected into the mass spectrometer. Quantification was performed by comparison with a standard curve obtained from pure nucleoside standards. The m^6^A to A ratio was calculated based on obtained concentrations.

### m^6^A RNA Immunoprecipitation Sequencing (m^6^A-IP-Seq)

m^6^A-IP-Seq was performed as described previously [35]. In brief, 5 μg of DNAse-treated total RNA were fragmented to approximately 200 bp of length. 500 ng of RNA was stored as input control at -80 °C. Fragmented RNA was subjected to two rounds of immunoprecipitation using Dynabeads Protein A/G (Invitrogen) and 5 μg of anti-m^6^A (Merck) antibody by incubation for 2 hours at 4 °C in a rotating platform. After washing, m^6^A-enriched RNA was eluted from the beads by adding 200 µl of RLT buffer from the RNeasy Mini Kit (Qiagen) and incubating for 2 minutes at room temperature. A magnetic separation rack was used to separate beads from m^6^A-RNA. The supernatant was collected in a new tube, and 100% ethanol was added. The mixture was transferred to an RNeasy Mini Elute column (Qiagen) and centrifuged and washed with 500 μL of RPE buffer (Qiagen), then with 80% ethanol. The m^6^A enriched RNA was eluted with nuclease-free water. RNA was quantified using the Agilent 2100 Bioanalyzer on an RNA 6000 Pico Bioanalyzer chip (Agilent). To confirm m^6^A enrichment, cDNA was synthesised using the SensiFast cDNA synthesis kit (Bioline), and SETD7 and GAPDH levels measured by RT-qPCR were used as a positive and negative control, respectively. For deep sequencing analysis, library preparation was performed using the SMARTER Stranded Total RNA Seq kit v2-Pico Input Mammalian kit (Takara Bio), following the manufacturer’s instructions. The libraries were amplified for 16 cycles (IP) or 12 cycles (input) of PCR. Library size and distribution were checked using the Agilent 2100 Bioanalyzer using the Agilent High-sensitivity DNA Kit (Agilent). Libraries were then sequenced using HiSeq2500 (Illumina) by Novogene (China), and a minimum of 20 million paired-end reads were obtained per sample.

### m^6^A RNA Immunoprecipitation (m^6^A-IP)-qPCR

For m^6^A-IP-qPCR, 10 µg of total RNA was incubated with 2 µg of anti-m6A antibody (Merck) or normal rabbit IgG (Sigma) in m^6^A-IP buffer (10 mM Tris-HCl, pH 7.5, 150 mM NaCl, 0.1% NP-40, and 200 U/ml RNasin) overnight at 4 °C. An aliquot (50 µl) of the Immunoprecipitation mixture was retained as the input fraction and stored at −80 °C. Pre-washed Dynabeads Protein G (20 µl; Invitrogen) were subsequently added to the RNA-antibody mixture and incubated for 4 h at 4 °C. The beads were then washed five times with m6A-IP buffer without RNasin. RNA bound to the beads was extracted following the same procedure described for m^6^A-IP-seq. RNA from the input fractions was purified using the RNeasy Mini Kit (Qiagen) according to the manufacturer’s instructions following the RNA cleanup protocol. cDNA was synthesised using iScript Reverse Transcription Supermix for RT-qPCR (Bio-Rad). The resulting cDNA was diluted 1:100 in nuclease-free water, and IRAK4 expression was analysed by RT-qPCR using a QuantStudio 5 Real-Time PCR System (Applied Biosystems).

### Chromatin Immunoprecipitation (ChIP)-qPCR

ChIP was performed using the EZ-Magna ChIP A/G Kit (Merck) as per manufacturer’s instructions. Briefly, macrophages were detached by incubation with accutase (Sigma) for 20 to 30 minutes. Cells were crosslinked with by incubation in 1% fresh formaldehyde (Sigma) for 10 minutes at room temperature and quenched with 1X glycine for 5 minutes at room temperature. After two washes with 1X ice-cold PBS, crosslinked samples were resuspended in cell lysis buffer (Merck) containing 1X protease inhibitor cocktail II (PIC II, Merck) and incubated on ice for 15 minutes. Cells were centrifugated at 500 x *g* for 5 minutes at 4 °C. After discarding the supernatant, the pellet was resuspended in nuclear lysis buffer (Merck) containing 1X PIC II. Next, lysates were sonicated using the QSonica 800R2 sonicator for 30 seconds on, 30 seconds off for 50 minutes total sonication time at 50% amplitude. Sonicated samples were centrifugated at 10000 x *g* for 10 minutes at 4 °C. 10% of sonicated chromatin was stored as input control. Supernatant was incubated overnight with the antibody of interest and Protein A/G beads (Merck) at 4 °C on a rotating platform. Following washes, ChIP elution buffer (Merck) containing RNAse A was added to beads-antibody-chromatin complex and input samples and incubated at 37 °C for 30 minutes. Next, 1 μL of proteinase K (Merck) was added to each sample and incubated for 2 hours at 62 °C 1500 rpm. After incubation, samples were heated at 95 °C, allowed to cool down and placed on a magnetic separator. Supernatants containing immunoprecipitated chromatin were transferred to fresh tubes. DNA was purified using AMPure XP beads (Agencourt). ChIP DNA was analysed by RT-qPCR using primers listed in Table S2.

### Polyribosome (PolyRibo)-qPCR

Polyribo SEC sample preparation and uHPLC Size Exclusion Chromatography (SEC) was performed as described before [63] with some modifications. To inhibit translation, 1X ice-cold PBS containing 1 mg/mL cycloheximide (Sigma) was added to LPS-primed THP-1 macrophages and incubated for 2 minutes at room temperature. Next, to detach macrophages, PBS containing cycloheximide was replaced by accutase (Sigma) containing 1 mg/mL cycloheximide; dishes were incubated for 20 minutes at 37 °C, 5% CO_2_. Cells were collected and washed with 1X ice-cold PBS containing 1 mg/mL cycloheximide by centrifugation at 350 x *g* for 5 minutes at 4 °C. After removing the supernatant, pellets were collected. Cells were lysed in polysome extraction buffer (20 mM HEPES-NaOH pH 7.4, 130 mM NaCl, 10 mM MgCl2, 1% CHAPS, 0.2 mg/mL heparin, 2.5 mM DTT, 50 μg/mL cycloheximide, 20 U SUPERaseIn (Promega), and complete EDTA-free Protease inhibitor (Roche)), incubated on ice for 15 minutes and then centrifugated at 17 000 x *g* for 10 minutes at 4 °C. The supernatant was filtered through a 0.45 μM ultrafree-MC HV centrifugal filter. RNA was quantified using Qubit, and protein was quantified using the Micro BCA Protein Assay kit (ThermoFisher). Filtrates were diluted to 10 mg/mL concentration based on BCA results, such that 1mg of protein is injected (100 μL per injection). For uHPLC size exclusion chromatography, an Agilent SECS 2000A, 5 μM particle, 7.8 x 300 mm silica column was used. 25 μL of Hyper Ladder 1kb (Bioline) were injected as standard. Chromatograms were monitored at UV absorbances of 215, 260 and 280 nm with 1 HZ of data collection by DAD. The flow rate was 0.8 mL/min. Fractions were collected into low protein binding 96-deep-well 1mL plates at 4 °C. After collecting all samples (500 μL each) and transferring to a 2 mL low binding tube, 1 mL of TRIzol LS (Invitrogen) was added to each sample and stored at -80 °C. RNA was extracted following the manufacturer’s protocol. RNA was diluted at 1:1000, and cDNA and RT-qPCR were performed using samples from all relevant fractions as described above. Primers sequences are listed in Table S2.

### RNA Immunoprecipitation (RIP)-qPCR

Macrophages were detached by incubation with accutase (Sigma) as described above. After two washes with 1X ice-cold PBS, cells were lysed in 2 volumes of lysis buffer (150 mM KCl, 10 mM HEPES pH 7.6, 2 mM EDTA, 0.5% NP-40, 0.5 mM DTT, 1:100 protease inhibitor cocktail II (Merck), 400 U/mL RNasin (Promega)) on ice for 5 minutes. Lysates were clarified by centrifugation at 500 x *g* for 15 minutes at 4 °C. Before RIP, 1/10 volume of lysate was saved as input in 1mL of TRIzol at -80 °C. The rest of the lysate was incubated overnight at 4°C with the antibodies of interest in a rotating platform. Dynabeads Protein G (Invitrogen) were added to each tube and incubated for 1 hour at 4 °C on a rotating platform. Before adding to the lysate, beads were washed twice with lysis buffer (without PIC or RNAsin). After incubation, the beads bound to immunoprecipitated material were washed five times with 1 mL ice-cold washing buffer (200 mM NaCl, 50 mM HEPES pH 7.6, 2 mM EDTA, 0.05% NP-40, 0.5 mM DTT, 200 U/mL RNAsin). The IP complex (that is the beads and molecules bound to it) was resuspended in PBS containing 1 μL of Proteinase K (Millipore) and digested for 1 hour at 62°C, 1000 rpm. Beads were separated from immunoprecipitated (IP) material in a magnetic rack for one minute. 1 mL of TRIzol was added to supernatants containing IP material. RNA was extracted by TRIzol followed by column (Qiagen) purification. cDNA synthesis and RT-qPCR were performed as described above using primers listed in Table S2.

### RNA decay

Cells were incubated with 10 μg/mL actinomycin D (Sigma) for 1, 2, 3 and 4 hours. Cells were harvested in 1mL of TRIzol and RNA extraction, cDNA synthesis and RT-qPCR were performed as described above. 18S was used as the normalization control for cDNA input. mRNA decay rate was estimated as described previously using GraphPad Prism 9.4 [64], by non-linear regression curve fitting (one phase decay) with parameters: least squares (ordinary fit), confidence level 95% and asymmetrical (likelihood) CI, with medium convergence criteria.

### Bioinformatic analysis

For m^6^A-IP-Seq, adaptor sequences and low-quality reads were trimmed from raw reads using Trimmomatic [65] under the default setting. FastQC was used to assess read quality, and STAR aligner was used to align clean reads to the human reference genome hg38 (ENSEMBL version 86) [66]. Samtools was used to select uniquely mapped reads to minimise the rate of false positives [67]. MACS2 was used to call peaks enriched in immunoprecipitated over corresponding input samples [68]. A threshold of FDR < 0.05 and an enrichment > 4 was used to retain significant peaks. The mergePeaks command from BEDTools software was used to merge peaks identified in both biological replicates. The intersectBed command from BEDTools was used to map overlapping peaks to the RefSeq gene annotation [69]. The *de novo* motif search tool from HOMER software (version 4.9.1) was used to identify enriched m^6^A motifs [70] and WebLogo was used to visualise motifs with the most significant *p*-values [71]. The Guitar R package was used to plot metagene profiles [72]. The gprofiler2 package [73] was used to perform gene ontology (GO) biological processes enrichment analysis. Lists of genes in human and mouse ontologies were acquired from AmiGO2 [74]. Human macrophage m^6^A-IP-Seq data was originally published as a data release in Pinello *et al.* [34], but was generated from the same experimental batch as the LPS-stimulated data.

For mRNA-Seq, Truseq3-PE adapter and poor-quality sequences were assessed using FastQC and trimmed by Trimmomatic [65] using the default settings. Trimmed reads were then aligned to the hg38 (ENSEMBL version 86) reference genome using STAR. FeatureCounts [75] was used to convert aligned short reads into read counts for each sample. R and DESeq2 [76] were used for data analyses. Expressed genes were identified as those with RPKM greater than 1 for at least one group of samples. Differentially expressed genes between two groups were identified using Wald statistics, with fold-change > 1.5 and *p* <0.05 after Benjamini-Hochberg correction. Human macrophage RNA-Seq data was originally published as a data release in Pinello *et al.* [34], but was generated from the same experimental batch as the LPS-stimulated data. Processed m^6^A-IP-Seq from mBMDMs stimulated with LPS were acquired from GSE162254 [50]. Annotation of peaks to genes from the GENCODE M10 annotation was performed using BEDTools. Conversion between mouse and human orthologues was performed using the Babelgene R package.

## Statistical analyses

Statistical significance was determined by two-tailed Student’s t-tests (when comparing two groups), one-way ANOVA with Dunnett’s multiple comparisons test (when comparing three groups) and the log-rank (Mantel-Cox) test (to compare survival) using GraphPad Prism 9.4.

## Data availability

m^6^A-IP-Seq and mRNA-Seq data have been deposited in the Genome Expression Omnibus under accession number GEO: GSE216483. Processed m^6^A-IP-Seq including bigWigs and peak calls from mBMDMs stimulated with LPS were acquired from GSE162254 [50].

## Acknowledgements

We thank Steven Allen and Mahmoud Azar for performing FACS, Immanuel Green for SELECT qPCR primer design, Shweta Tikoo and Rohit Jain for technical assistance, and Anne Senner and Alex Micati for coordinating CAPS patients’ blood collection. We also thank Hua-Bing Li for kindly providing *Mettl3^fl/fl^* mice. We thank Michelle van Geldermalsen for proofreading this manuscript. We thank Sydney MS and Sydney Cytometry for assistance with equipment. This work was supported by the Centenary Institute Program Support Grant and NHMRC Ideas Grants (#2010647 and #2037311) to J.J.-L.W., an ARC Discovery Project Grant (DP230102041) to J.J.-L.W. and J.W., and a CSL Centenary Fellowship to S.M.M. N.P. is a recipient of the Sydney Catalyst Postgraduate Scholarship, NHMRC Postgraduate Scholarship and the Arrow Bone Marrow Transplant Foundation Supplementary PhD Scholarship. This study is also supported by grants from the Noncommunicable Chronic Diseases-National Science and Technology Major Program (2023ZD0500400 to D.Y.) and the National Natural Science Foundation of China (No. 31871431, No. 31821002 to D.Y.).

## Contributions

N.P. performed most of the *in vitro* experiments with assistance from J.T., Q.L., C.N., A.Z., R.M.N.A, P.Y.B and M.M., R.S. and G.J.S. performed bioinformatics analysis. X.H, X.Y., and Z.C. performed experiments involving METTL3 KO mice. X.H. performed all experiments related to the atherosclerosis model. B.Rong and F.L. performed global m^6^A measurement using mass spectrometry. M.L. performed size exclusion chromatography for polysome fractionation experiments. J.W. and V.A. generated the METTL3 overexpression constructs and provided input on the METTL3 rescue experiments. O.R. and Y.O-R. provided Storm compounds and input on METTL3 inhibition-related experimental design. B.Roediger. and S-M.M. provided input on inflammasome-related experimental design. J.C. and D.S-G. provided access to CAPS patients. X.Z. and D.Y. supervised experiments performed in METTL3 conditional KO mice. N.P. and J.J-L.W. conceived the study and designed the experiments. J.J-L.W. supervised the overall project. N.P., X.H., G.J.S, D.Y. and J.J-L.W. wrote the manuscript with contributions from all authors.

---

**Figure S1.**
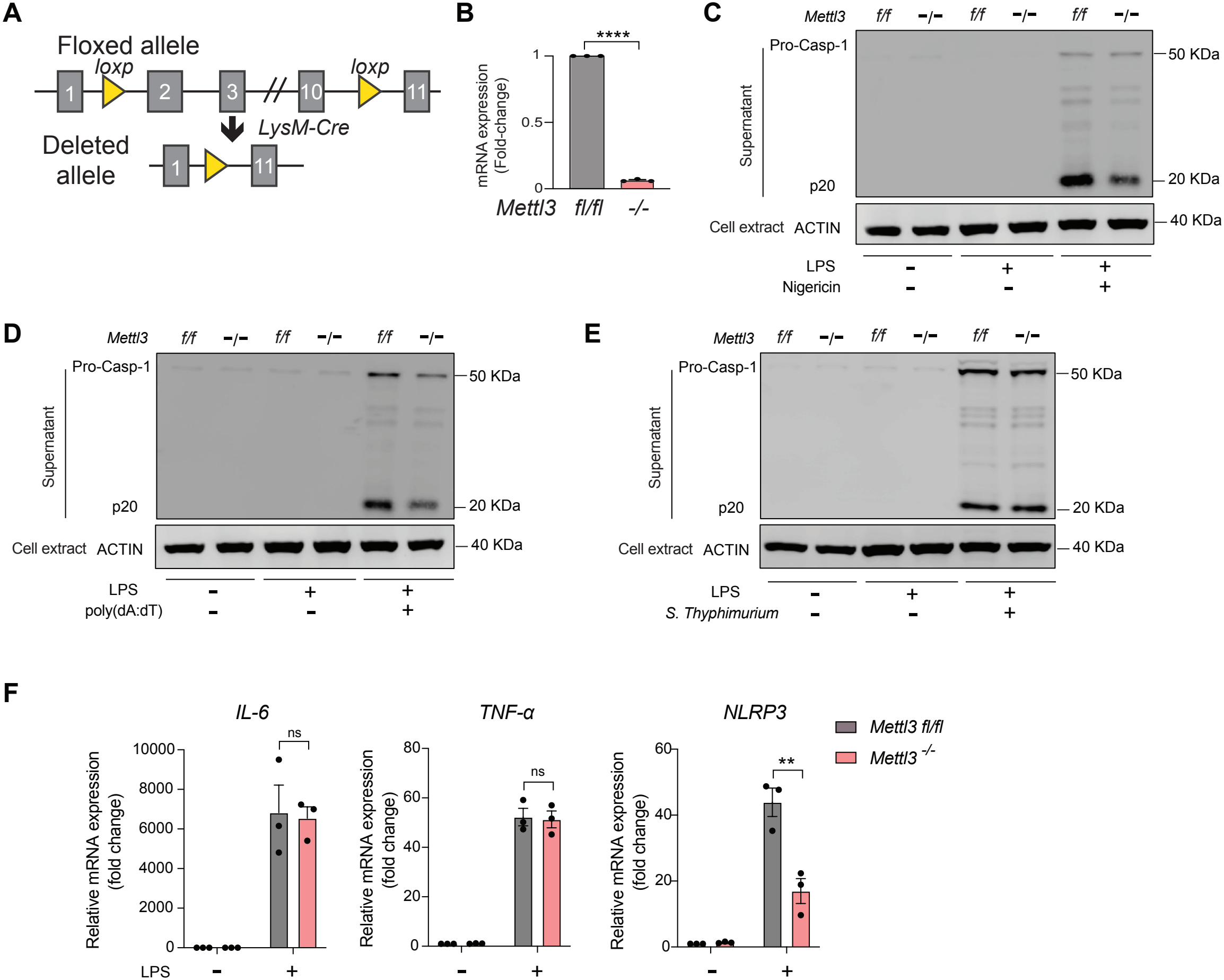
METTL3 depletion dampens the activity of the NLRP3 inflammasome *in vivo.* (**A**) Strategy for generating *Mettl3^fl/fl^* allele. (**B**) RT-qPCR analysis of *Mettl3* mRNA expression in mBMDMs isolated from *Mettl3^fl/fl^* and *Mettl3^-/-^* mice. (**C-E**) Western blot analysis of pro-caspase-1 (Pro-Casp-1), caspase-1 subunit p20 (p20) and ACTIN (loading control) in mBMDMs isolated from *Mettl3^fl/fl^* and *Mettl3^-/-^* mice after exposure to LPS and nigericin (C), poly(dA:dT) (D) and *S. Typhimurium* (E). (**F**) Relative mRNA expression of *IL-6*, *TNF-α*, and *NLRP3* in mBMDMs isolated from *Mettl3^fl/fl^* and *Mettl3^-/-^* mice at 6 h after exposure with LPS and nigericin. All data are from at least three independent experiments. Plots show mean ± SEM. **, *p* <0.01 and ****, *p* <0.0001 (unpaired two-tailed Student’s t-test).

**Figure S2.**
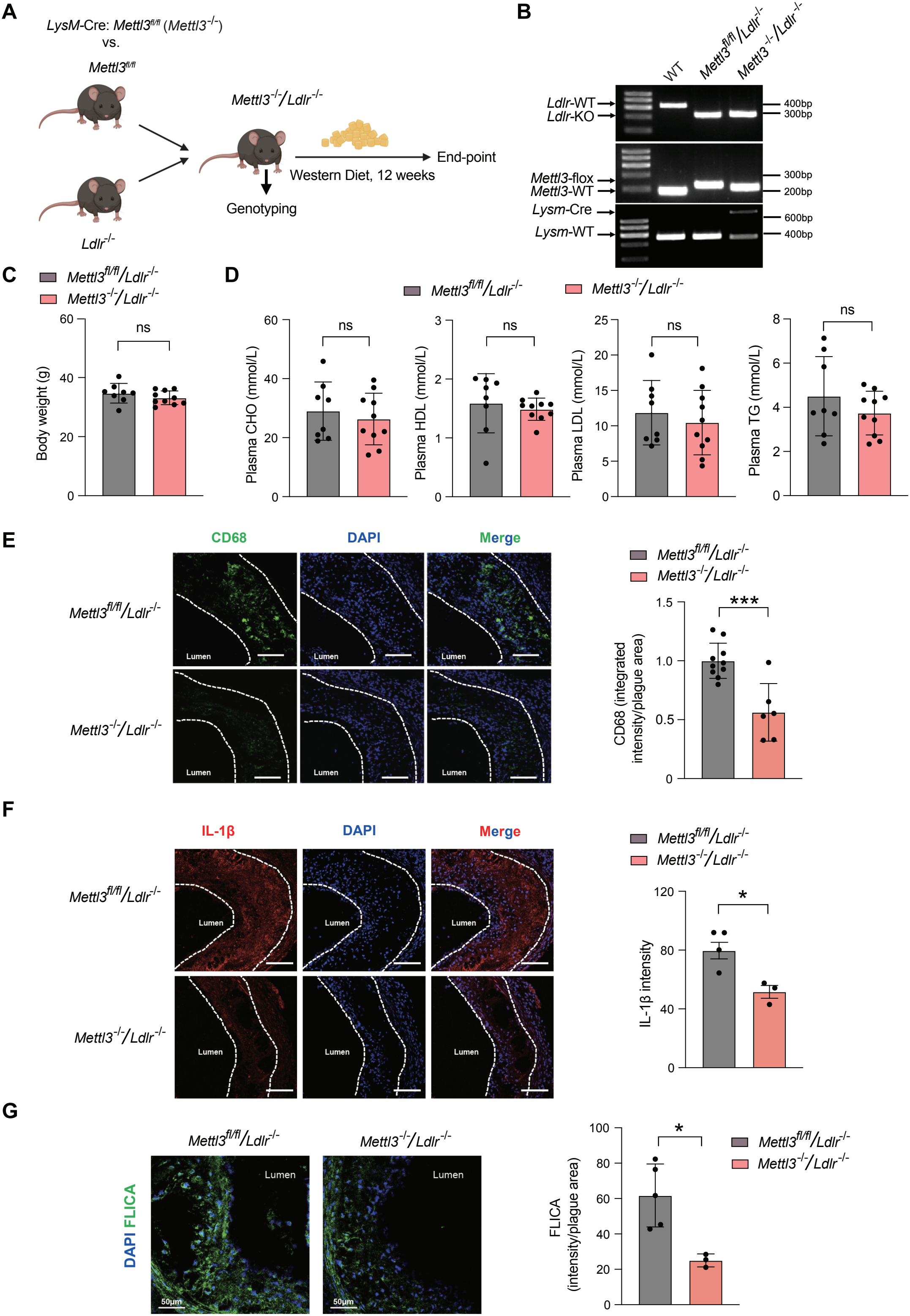
METTL3 ablation in myeloid cells mitigates inflammation during atherosclerosis *in vivo*. **(A)** Experimental strategy to study the role of myeloid-specific *METTL3* deficiency in the development of atherosclerosis. **(B)** Verification of *Mettl3* and *Ldlr* knockout. **(C, D)** Body weight (C) and plasma lipid profiles, including total cholesterol, TG, LDL, or HDL, in *Mettl3^fl/fl^/Lldr^-/-^* (n=8) and littermate controls (n=10) after 12 weeks of WD diet feeding. **(E, F)** Representative immunofluorescence images and quantification of CD68 (E) and IL-1β (F) expression in the aortic root plaques of WD-fed *Mettl3^fl/fl^/Ldlr^-/-^* and *Mettl3^-/-^/Ldlr^-/-^* mice. **(G)** Representative images and quantification of caspase-1 activity in aortic root sections using the FLICA probe (FAM-YVAD-FMK) to detect active caspase-1. Bar graphs represent mean ± SEM. *, *p* <0.05 and ***, *p* <0.001 (unpaired two-tailed Student’s t-test). ns, not significant.

**Figure S3.**
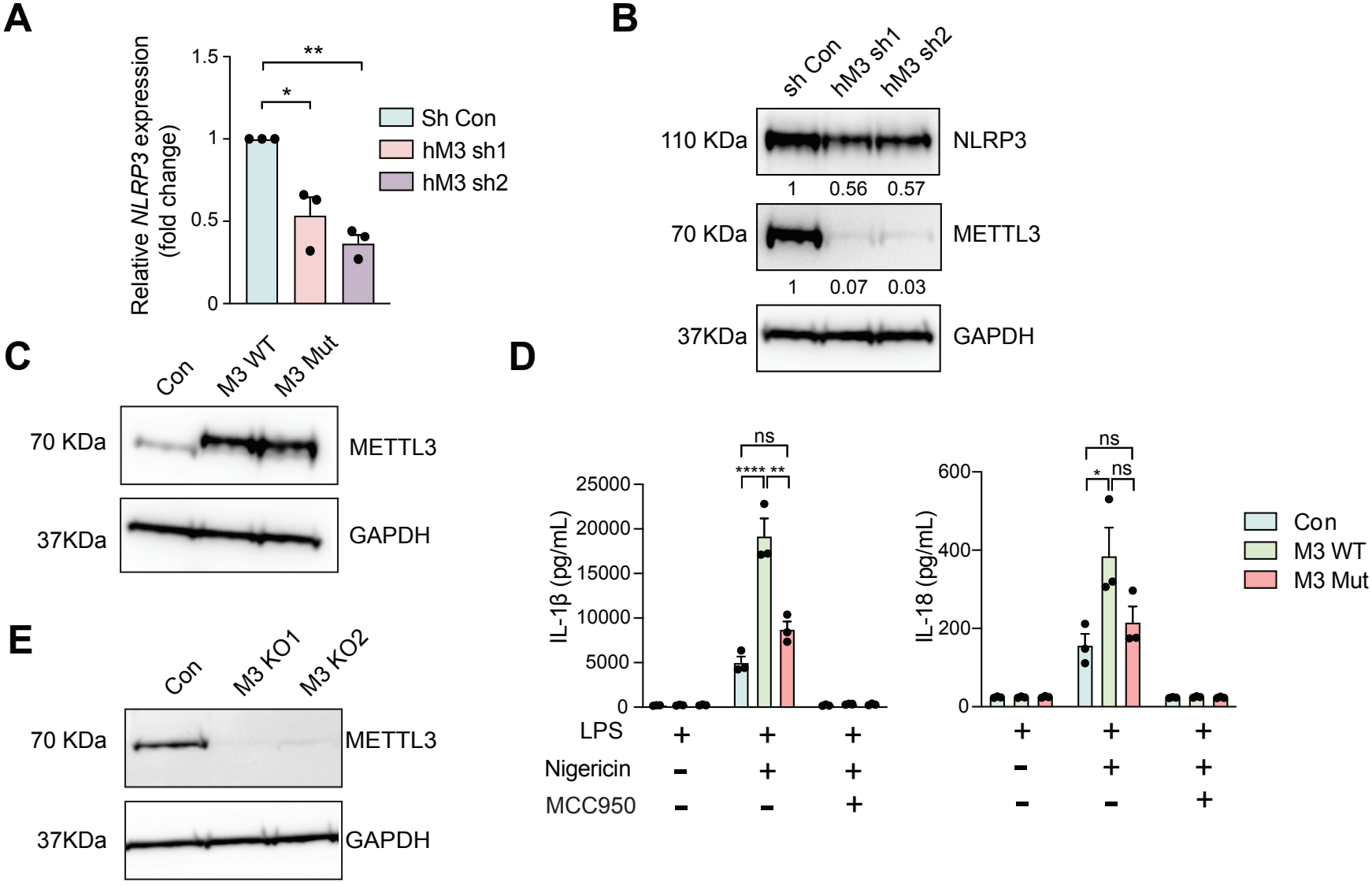
METTL3 expression affects NLRP3 inflammasome signaling in THP-1-derived macrophages. (**A, B**) Relative expression of *NLRP3* mRNA (A) and protein levels (B) in control (sh Con) and METTL3-depleted (hM3 sh1 and sh2) THP-1-derived macrophages primed with LPS. (**C**) Western blot showing METTL3 and GAPDH protein levels in THP-1 cells overexpressing wild type (M3 WT) or mutant (M3 Mut) METTL3. (**D**) Concentrations of IL-1β and IL-18 secreted by THP-1-derived macrophages overexpressing wild type (M3 WT) or mutant METTL3 (M3 Mut) stimulated with LPS and Nigericin. (**E**) Western blot showing METTL3 and GAPDH protein levels in two THP-1 METTL3-KO clones (M3 KO1 and KO2) generated by CRISPR Cas9. All data are from at least three independent experiments. Bar plots show mean ± SEM. *, *p* <0.05; **, *p* <0.01 and ****, *p* <0.0001 (one-way ANOVA with Dunnett’s multiple comparisons test). ns, not significant.

**Figure S4.**
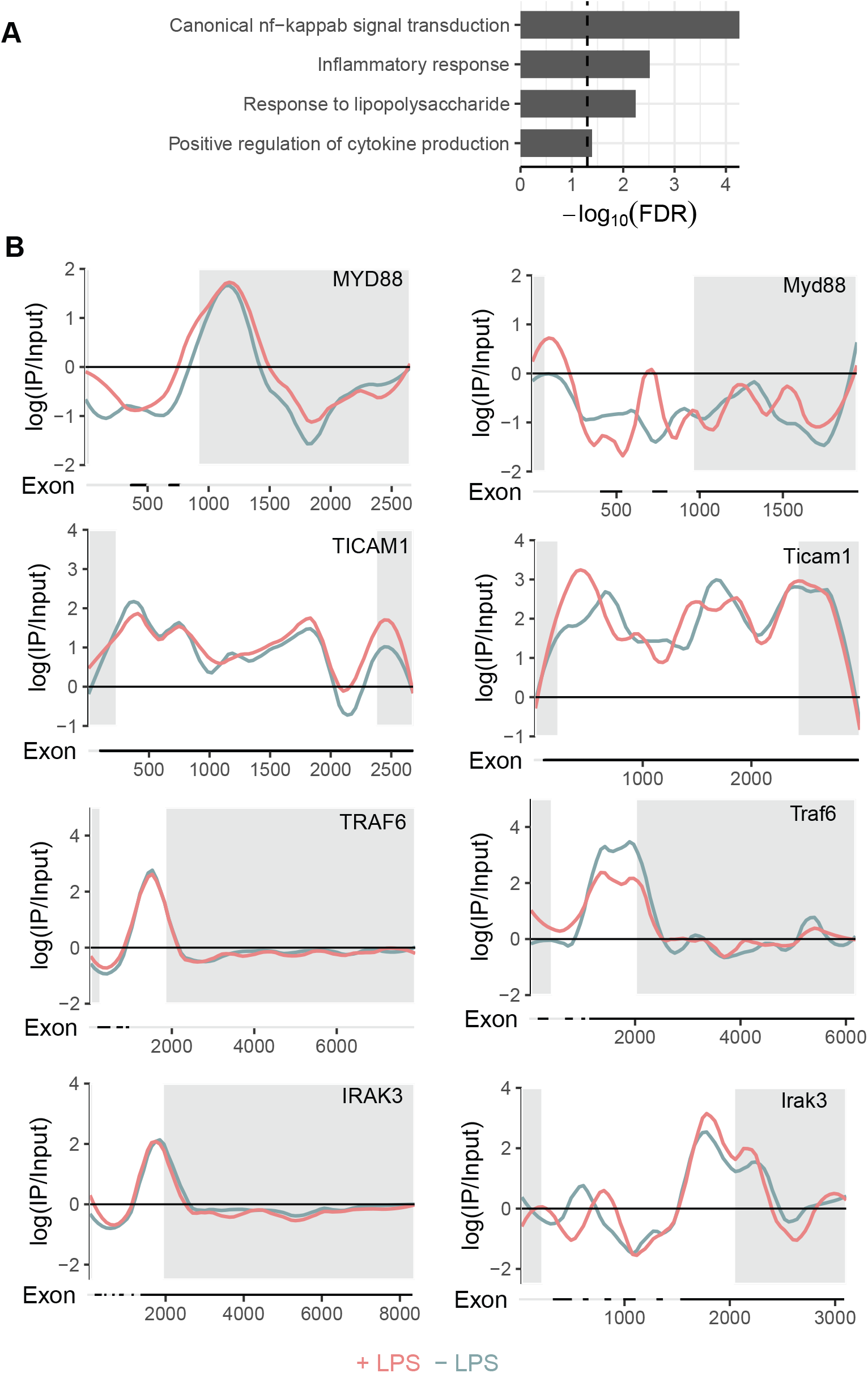
Conserved and divergent features m^6^A modifications on immune genes in human and mouse macrophage. (**A**) Gene Ontology analysis of transcripts with m^6^A in both human and mouse macrophages stimulated with LPS. FDR: false discovery rate. (**B**) Smoothed lineplots of the log ratio of read coverage across human and mouse orthologues (left and right, respectively) from m^6^A-IP-Seq immunoprecipitation (IP) versus input control (offset with +1 to avoid possible division by zero). The x-axis represents the nucleotide position (5′ to 3′) along the mature mRNA transcript. Exon annotations are shown along the x-axis, by alternately coloured lines in light grey and black. The light grey shaded regions indicate untranslated regions of the mRNA. A horizontal line is drawn at y=0, where IP and input are equal.

**Figure S5.**
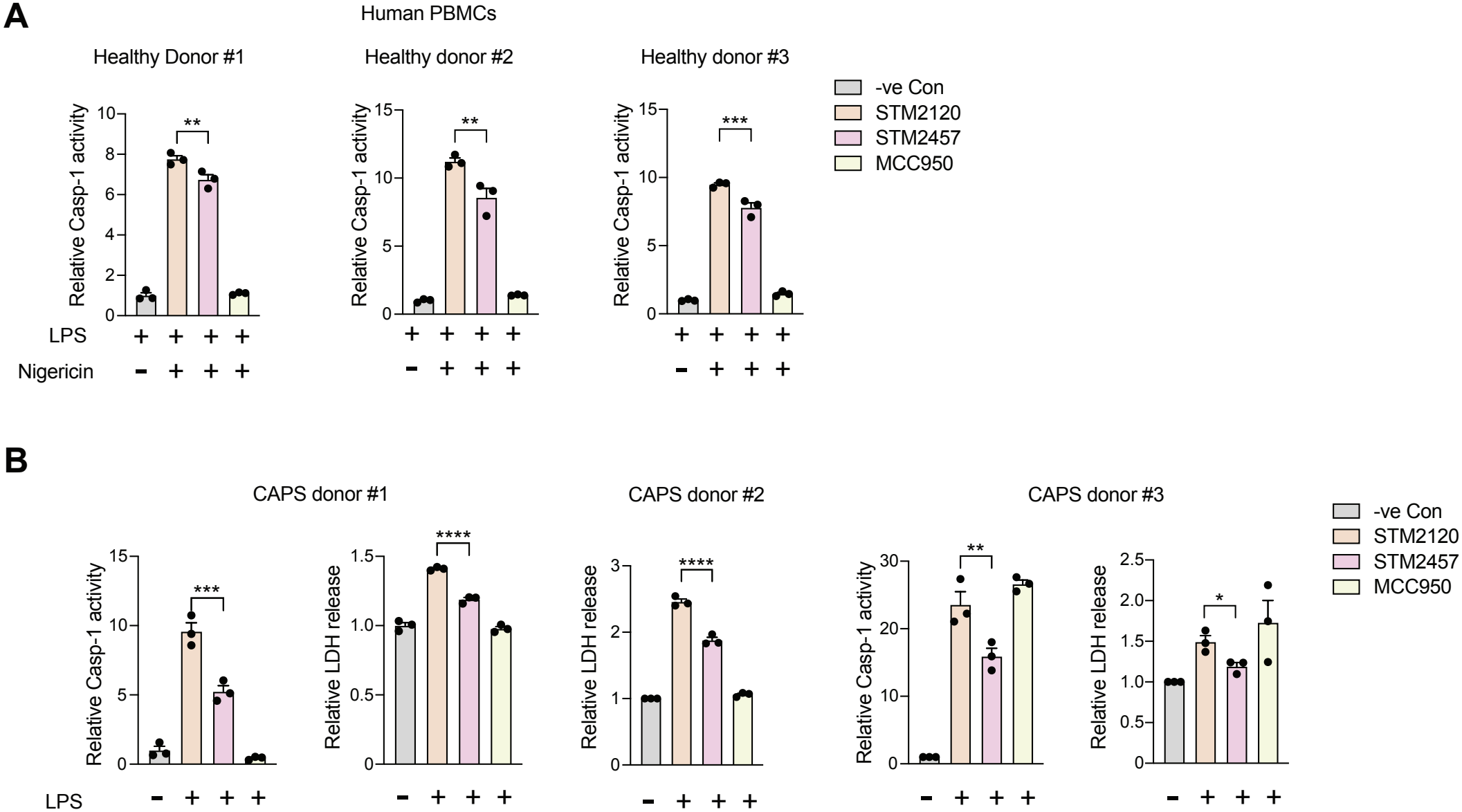
Pharmacological inhibition of METTL3 impairs NLRP3 inflammasome signaling in PBMCs isolated from CAPS patients. (**A, B**) Caspase-1 activity and LDH activity of PBMCs isolated from healthy donors (A) and Cryopyrin Associated Periodic Syndrome (CAPS) patients (B) pre-treated with STM2120, STM2457 or MCC950 followed by LPS and nigericin or LPS stimulation respectively. All experiments were performed in technical triplicates for each individual donor. Bar plots show mean ± SEM. *, *p* <0.05; **, *p* <0.01; ***, *p* <0.001 and ****, *p* <0.0001 (one-way ANOVA with Dunnett’s multiple comparisons test).

**Table S1:** Lists of m6A modified genes showing differential expression in THP-1-derived macrophages after LPS priming by mRNA-seq.

**Table S2:** Oligonucleotide sequences.

